# Afatinib Suppresses YAP1 Translation Through Interactions with the 5′ UTR

**DOI:** 10.64898/2026.12.08.772013

**Authors:** Melanie Pernak, Mo Yang, Sumirtha Balaratnam, Emilien Orgebin, Sakinah Owens, Jesse Spivey, William J. Moore, Colin C. C. Wu, John S. Schneekloth

## Abstract

RNA is often overlooked as a source for off target pharmacology in medicinal chemistry programs, and protein targets dominate drug discovery research even though many targets of interest are considered intractable. Detailed study of RNA regulatory elements as targets could both inform the observed pharmacology of approved drugs and aid the design of mechanistically new therapeutics. In this work, we identify a guanine-rich element within the 5′ untranslated region (UTR) of the Yes-associated protein 1 (YAP1) mRNA that folds into a G-quadruplex (rG4) in vitro and represses translation. Mutational analysis, reporter assays, and probe compounds establish this element as a targetable regulatory determinant for YAP1 translation. To assess whether FDA approved drugs interact with this structure, we utilized a quantitative, high-throughput surface plasmon resonance imaging–small-molecule microarray (SPRi-SMM) platform and identify multiple FDA-approved drugs that bind the YAP1 rG4. Among these, the covalent EGFR inhibitor afatinib reversibly binds and thermodynamically stabilizes the structure (K_D_ = 2.0 ± 0.2 μM, ΔT_m_ = 7.5 ± 1.1°C), and structure-activity relationship studies reveal the determinants for RNA binding are distinct from EGFR activity. Afatinib selectively suppresses translation of the wild-type YAP1 reporter in cell lysates (IC_50_ = 15.7 ± 4.3 μM) and reduces YAP1 protein levels in multiple cell lines, independent of EGFR expression levels. Ribosome profiling further reveals decreased YAP1 translation efficiency four-fold without corresponding effects on other rG4-associated transcripts. These findings establish the YAP1 5′ UTR as a chemically tractable regulatory element and reveal an unexpected RNA-associated component of the pharmacology of an approved anticancer drug.

## INTRODUCTION

Most drugs are designed to target proteins, although multiple studies have recently indicated that small molecules can extensively bind to cellular RNAs as well [1–4]. However, whether these binding events lead to functional consequences is far less clear and RNA binding is rarely considered in medicinal chemistry programs. Many drugs have unexplained toxicity, which can lead to poor outcomes or unintended pharmacological consequences. Therefore, studying known drugs with the potential to interact with RNAs could provide new perspectives and opportunities for drug repurposing efforts, help identify previously unexplained side effects, or even identify targetable RNAs as starting points for further study or alternative drug development efforts. RNA has extensive regulatory functions in virtually every aspect of gene expression[5], and the dysregulation of these processes has been implicated in numerous human diseases including neurodegenerative disorders, developmental syndromes, and cancers [6]. As a result, interest in understanding how small molecules interact with RNA has increased due to the potential for new opportunities to modulate disease-relevant pathways, probe basic biology, and expand the scope of drug discovery beyond the limitations of conventional protein-targeted approaches [4]. The appeal of RNA as a drug target is further reinforced by the remarkable complexity of the human transcriptome: the ENCODE project revealed that roughly 85% of the human genome is transcribed, whereas only about 1–2% ultimately codes for polypeptide sequences[7]. Some estimates suggest that approved small molecule drugs target a fraction as low as 0.05% of disease-associated gene products [8], meaning that a vast portion of the functional genome remains inaccessible to conventional protein-targeted small molecule therapeutics.

Like proteins, RNAs can fold into highly ordered secondary, tertiary, and quaternary structures that generate unique molecular surfaces and hydrophobic ligand-binding pockets capable of recognizing small molecules [9–13]. Structured RNA elements often display sufficient complexity to achieve specific molecular recognition, and complex folds such as pseudoknots are also often linked to specific biological functions.[8] Although drugs are typically designed to bind to well-defined hydrophobic pockets on proteins, whether known drugs bind to similar pockets on RNA is less studied. The realization that small molecules can target RNA has led to the emergence of RNA-targeted therapeutics as a powerful strategy for modulating disease-associated pathways [14]. By enabling modulation of gene expression upstream of protein synthesis, RNA-targeted small molecules offer new opportunities to selectively intervene in disease-associated pathways that are difficult or impossible to target at the protein level. Additionally, the presence of hydrophobic pockets suitable for small molecule binding suggests that known drugs may interact with RNAs serendipitously as well.

Among the structured RNA motifs identified to date, RNA G-quadruplexes (rG4s) have emerged as particularly attractive targets. rG4s are guanine-rich sequences that fold into stable, folded structures composed of stacked G-quartets stabilized by Hoogsteen hydrogen bonding and monovalent cations [15]. These structures are enriched within biologically important regulatory regions, including oncogene promoters (in DNA), splice sites, and untranslated regions of messenger RNAs. Viral RNAs are also often reported to contain rG4 structures [16, 17]. Particularly, rG4s in 5′ untranslated regions (5′ UTRs) have been shown to regulate translation initiation and protein expression [14, 15]. Recent studies have demonstrated that rG4s combine structural complexity, functional relevance, and ligandability, therefore maintaining a degree of structural specificity that distinguishes them from other RNA motifs [1, 18–21]. RNA structure is known to be dynamic, and it has been reported that rG4s in human cells are actively unfolded [22]. Many thousands of putative rG4-forming sequences exist in the transcriptome. However, because helicases and other factors actively unfold these structures, linking the folding state of a specific G4 to functional outcomes can be challenging. However, some studies have indicated a clear link between the potential of a sequence to fold into an rG4 and impact translational output [23, 24]. Also, multiple reports have characterized drugs as binding to rG4s. For example, one study of drug-RNA interactions reported that the FDA-approved antibiotic levofloxacin exhibited pervasive RNA-binding that was coupled to functional outcomes consistent with translational inhibition[25]. These findings establish rG4s as attractive but challenging regulatory elements for the development of RNA-targeted therapeutics. Many studies targeting G4s, including DNA and RNA, have been reported where both stabilizing and destabilizing the structure are reported to have diverse biological effects [26, 27].

Targeting rG4s that regulate translation is a particularly compelling strategy when the associated protein is unstructured or primarily lacks well-defined or hydrophobic pockets. For example, Yes-associated protein 1 (YAP1), a transcriptional co-activator that functions as a major downstream effector within the Hippo signaling pathway. YAP1 is a central regulator of cell proliferation, stemness, metastasis, immune evasion, and therapeutic resistance, and its aberrant activation has been implicated in numerous cancer types [28, 29]. Consequently, YAP1 has emerged as an attractive target for anticancer drug development within the Hippo-YAP pathway. However, direct pharmacological inhibition of YAP1 remains challenging because it functions primarily through protein–protein interactions (PPIs) and lacks conventional enzymatic active sites [30, 31]. Efforts to identify small molecules that target YAP1 directly have not yet produced potent, selective chemical probes or drug candidates, though antisense-based therapeutics are showing progress and moving forward in the clinic. However, recent bioinformatic analyses of noncanonical and long-loop rG4 structures identified a guanine-rich sequence within the 5′ UTR of YAP1 mRNA with the potential to form an rG4 structure [32]. Characterization of this region as a regulatory feature could provide an alternative opportunity for pharmacological intervention in the Hippo-YAP pathway.

In this study, we report that the rG4 within the YAP1 5′ UTR represses translation and is responsive to small molecule ligands. We developed a combined Surface Plasmon Resonance Imaging-based Small Molecule Microarray (SPRi-SMM) platform that enables rapid discovery of RNA-binding compounds in a high-throughput manner without labeling the RNA [33, 34]. We applied this SPRi-SMM screening platform to identify ligands of the YAP1 rG4 from a library of FDA-approved drugs. This screen indicated that multiple inhibitors of the epidermal growth factor receptor (EGFR), a tyrosine kinase, bind to the YAP1 rG4. Among these molecules, Afatinib, a second-generation FDA-approved covalent EGFR inhibitor was identified as a YAP1 rG4 binder [35, 36]. Structure–activity relationship studies using Afatinib analogs further unveiled the key structural determinants required for RNA recognition as distinct for those required for kinase inhibition. Through a combination of biophysical, biochemical, and cellular studies, we demonstrate that Afatinib stabilizes the YAP1 rG4, impairs translation efficiency, and reduces YAP1 protein expression in both EGFR positive and negative cell lines. Ribosome profiling revealed that afatinib treatment resulted in decreased ribosome occupancy and translation efficiency (TE) of the YAP1 transcript without impacting TE of a variety of other rG4-containing transcripts. Together, these findings reveal an unexpected activity of afatinib, whereby it suppresses the translation of YAP1 independent of its ability to inhibit EGFR, albeit at higher concentrations than those required for kinase inhibition. More broadly, this study has implications for understanding RNA off-target effects of FDA approved drugs and shows that the YAP1 transcript is targetable with druglike chemical matter [37].

## RESULTS

### Identification and functional validation of an rG4 structure within the YAP1 5′ UTR

To investigate elements within the YAP1 mRNA that regulate expression, we focused on a G-rich, putative RNA G-quadruplex (rG4)-forming motif embedded within the 5′ UTR 208 nt from the cap (**Figure 1A**). Our previous transcriptome-wide bioinformatic analysis, which aimed to identify putative rG4s with long loops, identified this sequence as a candidate worthy of further study [29]. Among approximately 3,845 predicted rG4s, 595 belonged to a subset of noncanonical quadruplexes, many of which contained long loops capable of adopting additional secondary structural elements such as hairpins. These hybrid architectures were expected to generate structurally complex recognition surfaces and may therefore represent attractive targets for selective small-molecule binding events. We used circular dichroism (CD) to confirm the folding of the putative G4 in solution using a 31 nt fragment from the YAP1 mRNA. The CD spectrum was characterized by a sharp positive ellipticity peak at 265 nm and a negative peak at 240 nm in a buffer containing 100 mM K^+^, consistent with a parallel-stranded G4 conformation **(Figure 1B, red line)**. This peak increased as a function of K^+^ concentration (up to 100 mM) (**Figure S1A and S1B**). In contrast, in the presence of 100 mM Li^+^ the CD spectrum revealed decreased peaks at 261 nm and 240 nm but increased negative peak at 210 nm, consistent with a stem-loop fold (**Figure 1B, grey line**). Melting studies performed by tracking the intensity of the peak at 265 nm in 1 mM K^+^ buffer as a function of temperature revealed a T_m_ of 63.5 ± 0.2 °C (**Figure S1C**).

**Figure 1.**
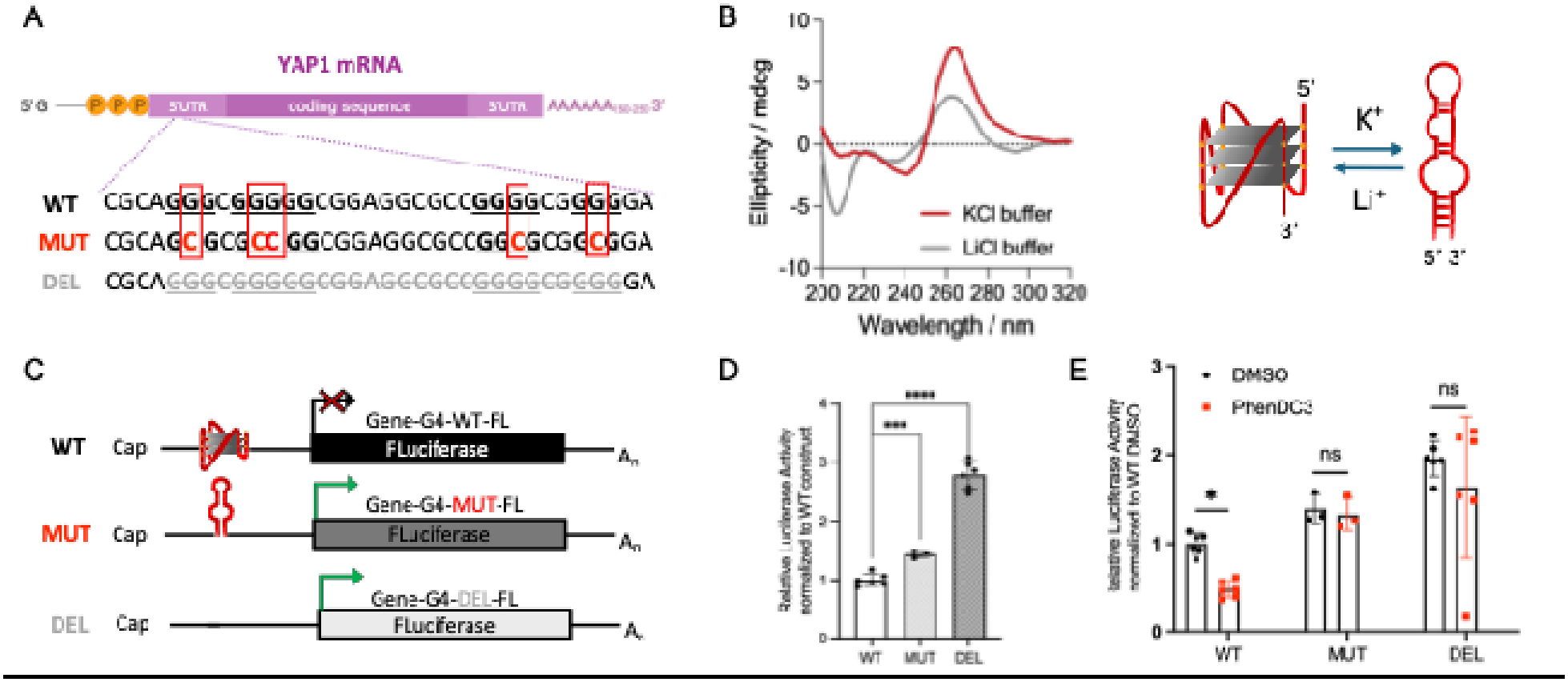
Identification, characterization, and functional analysis of an rG4 structure within the YAP1 5′ UTR. (A) Schematic representation of YAP1 mRNA demonstrating the putative rG4 sequence embedded in the 5′ UTR. Sequences of the rG4 wild type 5′ UTR, as well as mutant (MUT) and deleted (DEL) sequences used in reporter constructs, are shown. Guanine-rich regions predicted to form an rG4 structure are highlighted in bold and underlined. Mutated and deleted nucleotide residues are illustrated in red and grey, respectively. (B) CD analysis of the YAP1 rG4 sequence in 100 mM K^+^ and 100 mM Li^+^ buffers. (C) Schematic representation of luciferase reporter constructs containing the WT, MUT, or DEL YAP1 5′ UTR sequence upstream of the firefly luciferase coding region. (D) Relative luciferase activities of WT, MUT, and DEL constructs demonstrating the functional contribution of the YAP1 rG4 to translational regulation. (E) Relative luciferase activities of WT, MUT, and DEL constructs in the presence of 1 µM of a pan-G4 ligand, PhenDC3. Data are presented as mean ± SD from at least three replicates (WT & DEL groups, n=6; MUT group, n=3). Statistical significance was determined by one-way ANOVA with appropriate Brown-Forsythe post hoc testing.

To further probe the functional role of this structure in translation, we generated firefly luciferase reporter constructs containing either the wild-type (WT) YAP1 5′ UTR, mutated (MUT), or deleted (DEL) rG4 sequence (**Figure 1A, C and Figure S2**). We used *in vitro* translation assays with these constructs in rabbit reticulocyte lysates. Here, the MUT construct was translated slightly more efficiently while the DEL construct was translated at a significantly higher level, illustrating the repressive role of this sequence in translation (**Figure 1D**). We next used the pan-G4 binding ligand PhenDC3 for functional modulation of the reporter constructs. We observed incomplete but statistically significant inhibition of translation with PhenDC3, and no significant effects with MUT or DEL reporters (**Figure 1E**). Taken together these data support that the G4-forming sequence in the 5′ UTR of the YAP1 mRNA is both repressive for translation and targetable with small molecules.

### Afatinib binds to the YAP1 rG4

Having established the YAP1 rG4 as a functional regulatory element, we inquired whether FDA approved drugs interacted with this sequence using a combined surface plasmon resonance imaging-based small molecule microarray (SPRi-SMM) platform. Our laboratory and others have used microarray-based approaches to identify ligands for structured RNAs in a variety of formats [33, 38]. This novel strategy combines high-throughput SMM screening with real-time SPR binding detection to quantify binding affinities in real time for thousands of small molecule-RNA interactions, without requiring a label on the RNA (**Figure 2A**). A library of 1,152 FDA-approved compounds arrayed on an SPRi surface and covalently linked using 3D-diazirine surface chemistry. SPRi was performed using the 31 nt YAP1 (WT) rG4-forming sequence (**Figure 1A**) at a concentration of 5 µM. Hits were selected using thresholds of signal intensity greater than three times background and regeneration values exceeding 90% [39]. Application of these criteria yielded 25 hits, corresponding to a hit rate of ∼2.2% (**Figure 2B and Figure S3**). To validate the screening results, a traditional SPR analysis was performed by immobilizing biotin-labeled WT YAP1 5′ UTR RNA and injecting the compound solution individually at a concentration of 50 µM. Of the tested hits, 80% (20/25) were confirmed in this counter screen, demonstrating that this screening approach is robust and feasible for RNA-targeted ligand discovery. Among the 25 hits, two compounds (**Figure 2C**, compound 1: red line, compound 2: black line) belonged to the EGFR inhibitor family and shared substantial structural similarity (**Figure S3 and Table S1**). Dose-response SPR experiments revealed a high-micromolar range K_D_ for both compounds (**Figure 2D**: 33 ± 12 µM, compound **1**, Erlotinib; **Figure E**: 58 ± 16 µM, compound **2**, Icotinib). We next evaluated a focused collection of 16 clinically approved and experimental EGFR inhibitors to determine whether YAP1 G4 RNA recognition represented a broader property of this inhibitor class (**Figure S4**). Structure-based chemical similarity clustering analysis, paired with CD melting (ΔT_m_) assays revealed that several EGFR inhibitors interact with the YAP1 rG4 structure. Among these inhibitors, Afatinib (**Table 1 and Figure 3A, compound 3**) emerged as the most potent ligand with a K_D_ of 2.0 ± 0.2 μM by SPR (**Figure 3B, C**) and thermal stabilization of the YAP1 rG4 (ΔT_m_ = 7.5 ± 1.1°C) **(Figure 3D).** Although Afatinib is a covalent EGFR inhibitor, its binding to the YAP1 rG4 is reversible, as confirmed by both SPRi and SPR (**Figure 3B**). Several structurally related inhibitors also exhibited measurable activity, suggesting that common molecular features within the EGFR inhibitor family may contribute to RNA recognition. Of the EGFR inhibitors studied, Afatinib had the strongest binding and highest thermal stabilization observed and was selected for further study.

**Figure 2.**
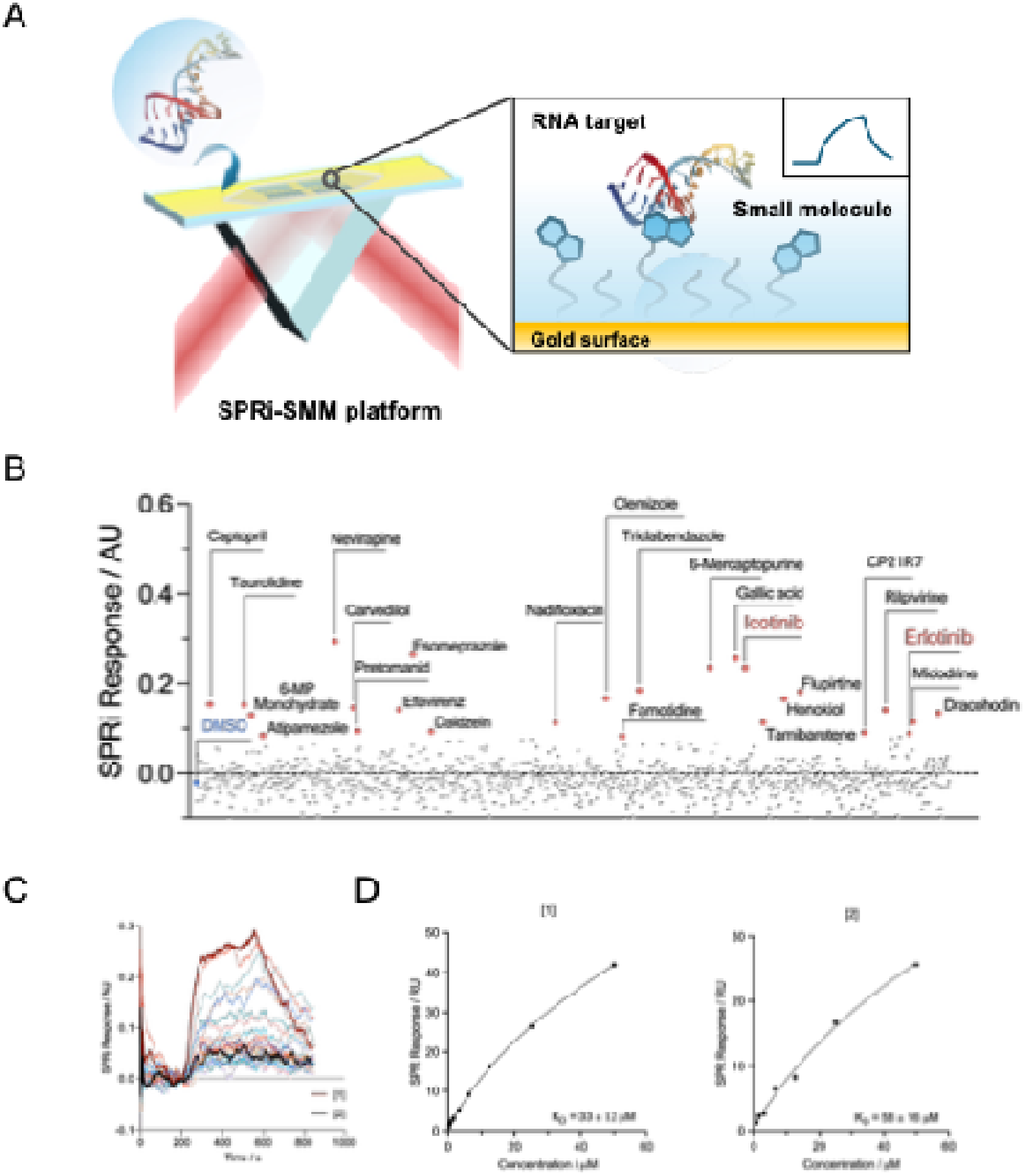
A combined high-throughput SMM-SPRi screening strategy of FDA-approved drug library identifies EGFR inhibitors as a class of YAP1 rG4-binding molecules. (A) Schematic illustration of the SMM screening platform combined with the SPRi binding event detection method. Primary screening of 1,152 FDA-approved drugs against YAP1 rG4 mRNA target was performed. (B) SPRi screening results obtained after evaluating the FDA-approved library at 5 µM against the YAP1 rG4 RNA. Compounds displaying significant binding responses are highlighted (red dots). Hits were scored using the criteria of binding level >3X noise and regeneration rate >90%, with a hit rate of 2.2% (25/1152). (C) Binding curves of the 25 hits identified by SMM-SPRi during the screening campaign. (D) The SPR binding curves and corresponding dissociation constants (K_D_) for compound **1** (Erlotinib) and **2** (Icotinib) demonstrating the two EGFR inhibitors as the representatives for YAP1 rG4 binding. The structures of the two molecules are shown in **Table S1**.

**Figure 3.**
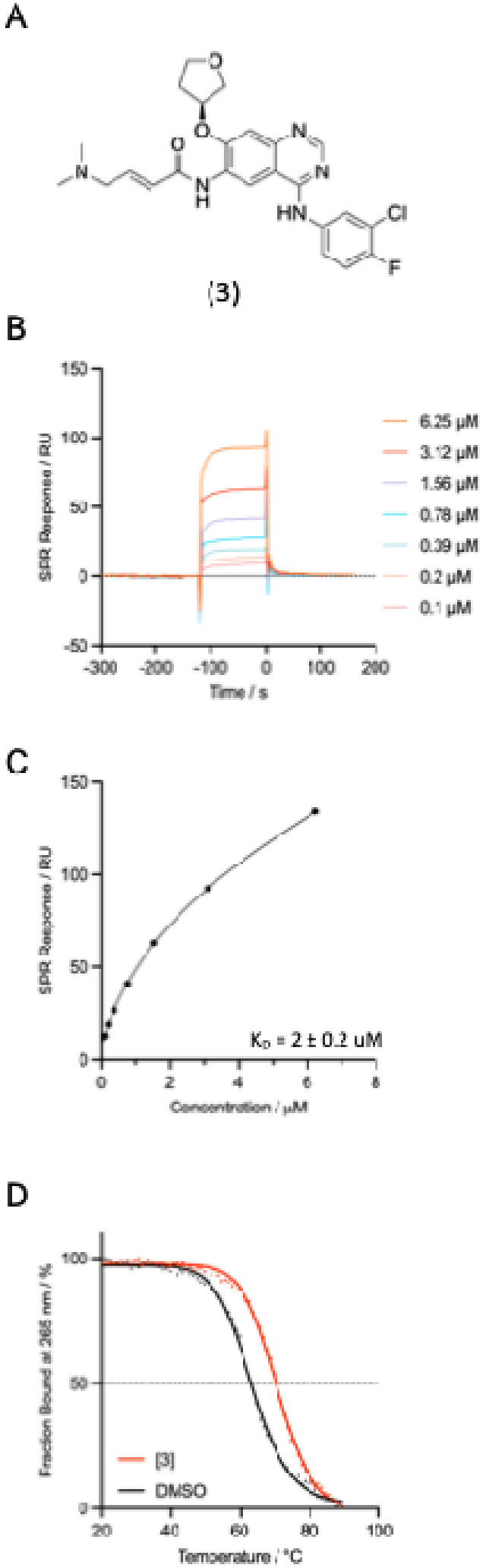
Afatinib (**3**) reversibly binds and stabilizes the YAP1 RNA G-quadruplex. (A) Chemical structure of Afatinib, an FDA-approved covalent EGFR inhibitor. (B) SPR sensorgrams showing concentration-dependent binding of Afatinib to the YAP1 rG4. (C) K_D_ determination using steady-state fitting model of data from (B). (D) CD thermal melting experiments illustrating a stabilization of the YAP1 rG4 structure by afatinib.

**Table 1.** Binding affinity of FDA-approved (1 to 8) and non-FDA-approved (9 to 16) EGFR inhibitors and their effect on YAP1 rG4 thermal stability.

| **Compound** | **Name** | **K<sub>D</sub> by SPR (µM)** | **ΔT<sub>m</sub> by CD (□)<sup>a</sup>** |
|---|---|---|---|
| **1** | Erlotinib | 33 ± 12 | 1.6 ± 0.9 |
| **2** | Icotinib | 58 ± 16 | 1.4 ± 0.5 |
| **3** | Afatinib | 2 ± 0.2 | 7.5 ± 1.1 |
| **4** | Dacomitinib | 6.7 ± 1.2 | 11.8 ± 0.2 |
| **5** | Gefitinib | 8.5 ± 2.4 | 8.0 ± 0.6 |
| **6** | Lapatinib | N/A<sup>b</sup> | 5.5 ± 0.7 |
| **7** | Neratinib | 3.5 ± 0.5 | 5.7 ± 0.8 |
| **8** | Osimertinib | 7.8 ± 1.6 | 8.8 ± 0.8 |
| **9** | AZ-5104 | 3.8 ± 0.3 | 4.4 ± 1.3 |
| **10** | Canertinib | 11.2 ± 3.1 | 9.6 ± 0.7 |
| **11** | EGFR-IN-12 | N/A<sup>b</sup> | 0.7 ± 1.2 |
| **12** | Poziotinib | >50 | 0.4 ± 0.4 |
| **13** | Sapitinib | 30.9 ± 8.1 | 2.3 ± 1.4 |
| **14** | Zorifertinib | >50 | 1.4 ± 0.6 |
| **15** | Saracatinib | >50 | 0.77 ± 0.3 |
| **16** | N4-(3-Chloro-4-fluorophenyl)-7-methoxyquinazoline-4,6-diamine | 47.1 ± 12.9 | 1.2 ± 0.4 |

a. ΔT<sub>m</sub> values were measured using in the presence or absence of compound at the same concentration (10 µM).
b. N/A, no binding observed during SPR titration.

### Structure–Activity Relationship analysis of Afatinib and analogues

To investigate the structural determinants governing RNA recognition, a focused library of Afatinib (**3**) analogues was chemically synthesized or purchased and evaluated using both SPR and CD melting assays to establish a structure-activity relationship for RNA binding (**Table 2, Table S2**). Modifications included stereochemical inversion, replacement of the tetrahydrofuran substituent, and incorporation of alternative warhead functionalities. Several analogues retained measurable affinity for the YAP1 rG4. Notably, the R-enantiomer of Afatinib (**17**) showed only a 2-fold weaker affinity (K_D_ = 4.2 ± 0.5 µM) and stabilizes the rG4 slightly better (ΔT_m_ = 8.1 ± 0.2 °C). Thus, binding is likely not driven by a highly stereospecific recognition event. However, the (dimethylamino) but-2-enamide groupseems essential because removing this side chain as shown in compounds **18** and **19** causes a 6- to 9-fold weaker binding and almost a complete loss of thermal stabilization (ΔT_m_ value decreased from 7.5 to 1.0 °C). This suggests that the side chain contributes to binding with the RNA, potentially through electrostatic interaction with either the phosphodiester backbone, loops or grooves. Overall, the quinazoline core alone is insufficient to ensure strong binding with the rG4 structure. Evaluation of compounds **20** and **21**, illustrated that eliminating the basic tertiary amine, while retaining the acrylamide or propanamide, causes a drastic affinity loss (>10 fold). This is consistent with the previous observation that removing the basic amine negatively affects the affinity. Disarming or reducing the covalent warhead while retaining a basic secondary or tertiary amine (**22**, **23**) results in a similar or moderately weaker affinity with a slight erosion of thermal stability (**Table 2**). Replacement of the dimethyl amine with a more polar, bulkier, less basic morpholine group (**24**) results in a slight decrease (3-fold) in affinity (K_D_ = 6.7 ± 1.7 µM) and moderate rG4 stabilization (ΔT_m_ = 6.9 ± 1.7 °C). RNA recognition is therefore likely driven more by scaffold positioning rather than by a simple positive charge. Overall, our data indicate that multiple compounds with similar features retain binding to the G4: a quinazoline core, an extended carboxamide side chain bearing a basic amine and an aromatic substituent. On the other hand, the functionality that is critical for Afatinib EGFR activity and function (furan stereochemistry, the terminal amine identity and the covalent warhead) are less important for rG4 binding. These findings identify the carboxamide side chain as a key aspect of the pharmacophore for YAP1 rG4 engagement and provide potential starting points for the future optimization of Afatinib-derived RNA-targeted ligands. Importantly, analogs **17** and **24** preserved most binding affinity for the G4 while modulating aspects of the structure such as the acrylamide or dimethylamino group. We therefore chose evaluated these two compounds in *in vitro* translation assays, to compare with Afatinib (**3**) and their effect on the YAP1 protein production in cancer cells.

**Table 2.** Structure–activity relationship (SAR) analysis of (S)-Afatinib and its analogs.

| **Compound** | **Stereochemistry** | **R<sup>1</sup>** | **K<sub>D</sub> (μM)** | **ΔTm by CD (□)** |
|---|---|---|---|---|
| **3** | S |  | 2 ± 0.2 | 7.5 ± 1.1 |
| **17** | R |  | 4.2 ± 0.5 | 8.1 ± 0.2 |
| **18** | S | H | 12.5 ± 1.7 | 1.1 ± 0.4 |
| **19** | R | H | 17.7 ± 4.6 | 1.0 ± 0.9 |
| **20** | S |  | 23.1 ± 7.6 | 2.2 ± 1.3 |
| **21** | S |  | 52.9 ± 9.9 | 2.0 ± 1.4 |
| **22** | S |  | 4.2 ± 1.7 | 5.0 ± 0.6 |
| **23** | S |  | 3.5 ± 1.5 | 4.6 ± 0.1 |
| **24** | S |  | 6.7 ± 1.7 | 6.9 ± 1.7 |

### Afatinib and two analogs suppresses YAP1 translation through an EGFR-independent mechanism that relies on the rG4 sequence

Compounds **3**, **17**, and **24** had good binding and robust stabilization of the YAP1 rG4, in order to determine if those properties modulated YAP1 rG4 translation, dose-response *in vitro* translation experiments were performed using the WT and MUT reporter constructs. All three compounds induced a dose-dependent inhibition of translation for the WT reporter construct (**Figure 4A**, red lines), consistent with previous assays (**Figure S5A and 5B**). In contrast, no significant effect was observed for the translation of the MUT construct in the presence of increasing doses of compounds **3**, **17,** or **24** until the highest concentrations, (**Figure 4A, black lines**), demonstrating that translational repression requires the presence of an intact WT sequence in the 5′ UTR of the YAP1 mRNA to observe the strongest effect. Moreover, to determine whether this mechanism extends to endogenous YAP1 regulation, protein expression was evaluated in both EGFR+ (HCC827) and EGFR-negative (SW620) YAP1-expressing cancer cell lines. After confirming YAP1 and EGFR proteins expression profile in each cell line (**Figure 4B**), both cell lines were treated with increasing doses of compound **3**, **17**, and **24**. Immunoblot panels display a dose-dependent reduction of the YAP1 protein levels in SW620 cells after 24 h incubation (**Figure 4C**). Treatment with compound **17** exhibited a similar trend while compound **24** displayed weaker activity in this assay. In HCC827 cells, compound **3** also induced a clear dose-dependent decrease of YAP1 levels and compounds **17** and **24** exhibited decreases in YAP1 levels at the highest concentrations (**Figure 4D**). The observation that the same rank order is generally maintained in both cell lines argues that RNA-mediated target engagement contributes significantly to the biological response, rather than chemical inhibition of EGFR.

**Figure 4.**
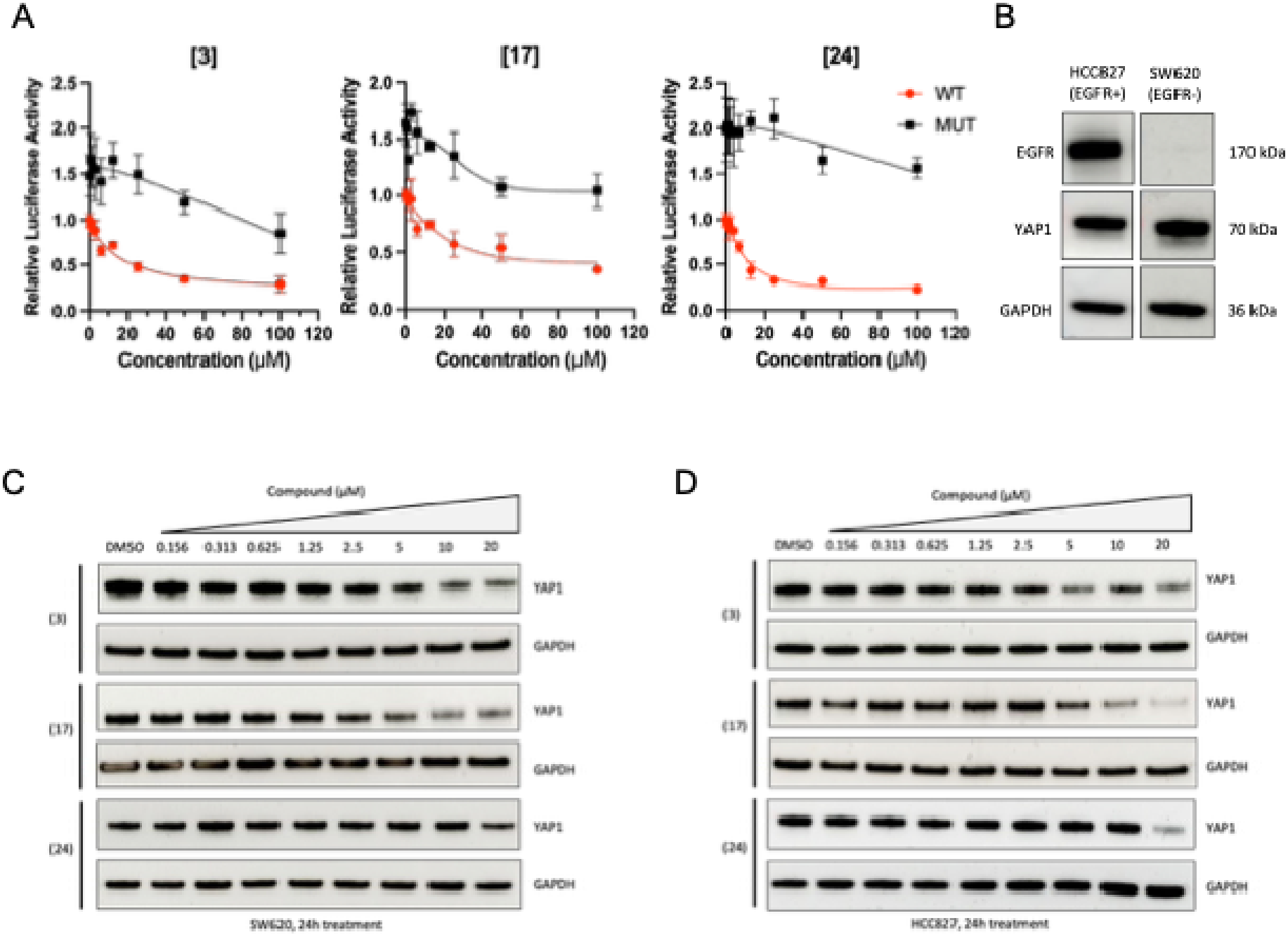
Compounds **3**, **17**, and **24**, suppress YAP1 translation and reduce YAP1 protein levels in EGRF positive and negative cancer cell lines. (A) Dose-dependent effects of compound **3**, **17** and **24** on YAP1 translational activity *in vitro* measured using WT and MUT YAP1 5′ UTR luciferase reporter construct. (B) Representative Western blot analysis of basal EGFR and YAP1 proteins expression in untreated HCC827 (EGFR+) and SW620 (EGFR-) cancer cells. GAPDH served as a loading control. (C, D) Representative Western blot analysis of YAP1 protein expression in SW620 cell line (C) and HCC827 cell line (D) following 24 h treatment with increasing concentrations of compound **3**, **17** and **24**.

### Afatinib treatment reduces YAP1 translation

To test the hypothesis that afatinib suppresses YAP1 translation in an EGFR-independent manner, we performed Ribo-seq (ribosome profiling [40]) together with RNA-seq in afatinib-treated HCC827 and SW620 cells. Ribo-seq measures ribosome occupancy on YAP1 transcripts whereas RNA-seq quantifies changes in mRNA abundance following afatinib treatment. Consistent with our immunoblotting results (**Figure 4C and 4D),** afatinib treatment decreased overall ribosome occupancy across the YAP1 coding region in both HCC827 (**Figure 5A**) and SW620 cells (**Figure 5B**), whereas RNA-seq showed no significant changes in YAP1 mRNA abundance (**Figure S8A and S8B**). Consequently, YAP1 translation efficiency (TE), defined as ribosome occupancy normalized to mRNA abundance, was reduced by 4-fold in HCC827 (**Figure 5C**) and 2.5-fold in SW620 cells (**Figure 5D**), providing further evidence that afatinib suppresses YAP1 translation independent of EGFR status. We did not detect significant ribosome pausing within the YAP1 coding region, suggesting that afatinib primarily suppresses initiation rather than elongation of YAP1 translation.

**Figure 5.**
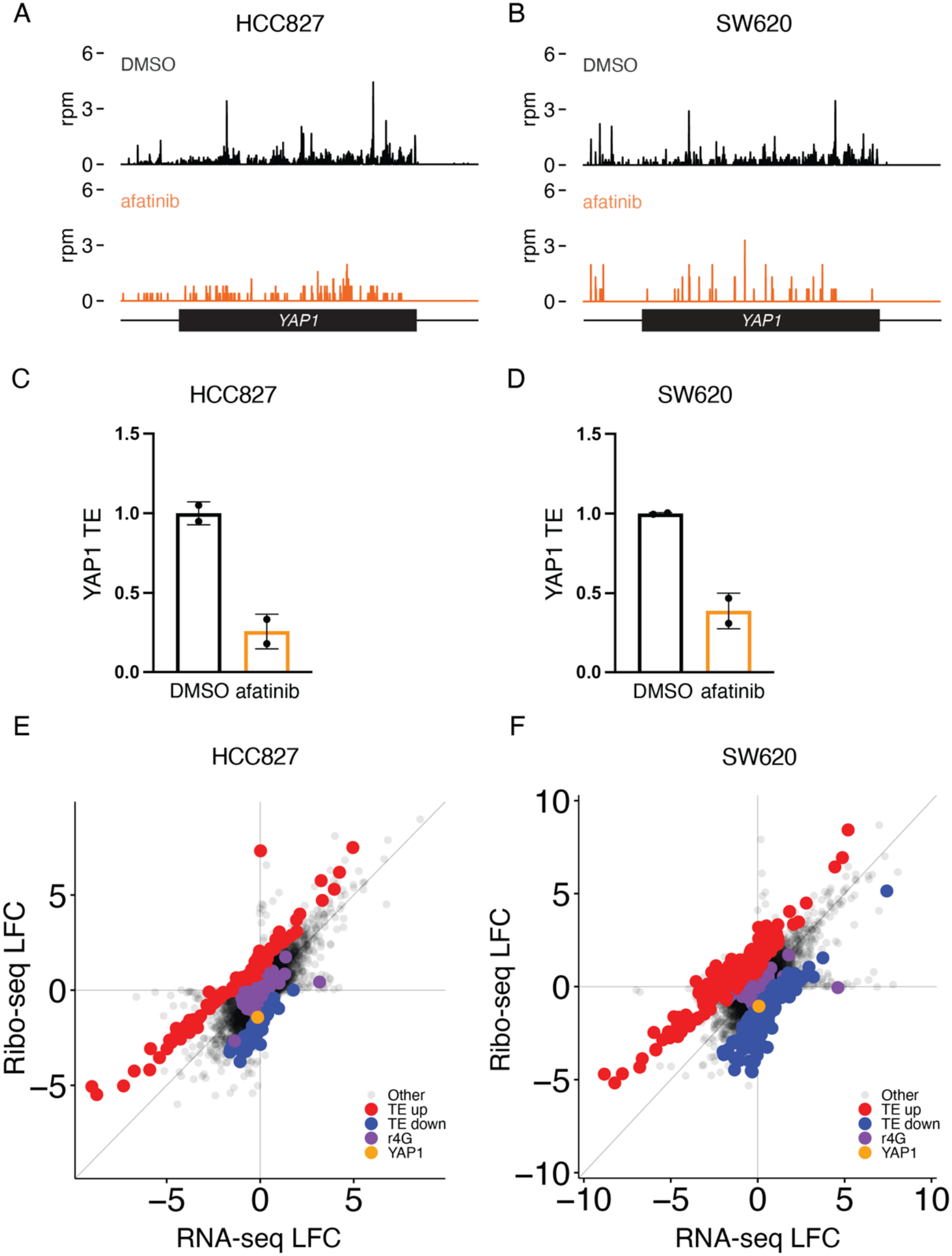
Ribosome occupancy and translation efficiency of YAP1 following afatinib treatment. (A-B) Representative ribosome footprints across the YAP1 transcript in HCC827 (A) and SW620 (B) cells following 24 h of afatinib treatment. (C-D) Fold changes in YAP1 translation efficiency (TE) in afatinib-treated HCC827 (C) and SW620 (D) cells relative to untreated controls. Error bars represent the standard deviation. (E-F) Gene-level log_2_ fold changes measured by RNA-seq (x-axis) and Ribo-seq (y-axis) in afatinib-treated HCC827 (E) and SW620 (F) cells relative to untreated controls. Genes with significantly increased or decreased TE are highlighted in red and blue, respectively. Genes encoding transcripts with previously reported rG4 structures in their 5′ UTRs [29] are highlighted in purple. YAP1 is highlighted in orange.

To characterize transcriptome-wide translational remodeling following afatinib treatment, we next performed differential translation efficiency analyses [41]. Consistent with our gene-specific analysis, YAP1 TE was significantly reduced in both cell lines (**Figures 5E and 5F**, orange dots; **Tables S3 and S4**). By contrast, this effect was not broadly observed among other previously identified mRNAs containing rG4 structures in their 5′ UTRs [29], the majority of which displayed little or no statistically significant changes in TE following afatinib treatment (**Figures 5E and 5F**, purple dots). In parallel, afatinib also activated the unfolded protein response (UPR) through the ER stress-responsive PERK-eIF2-ATF4 axis [42], with increased bypass of ATF4 upstream open reading frames (uORFs) in both HCC827 (**Figure S7C**) and SW620 (**Figure S7D**). This was accompanied by significant increases in the mRNA abundance of canonical ATF4 target genes, including DDIT3 (CHOP), ATF3, and ASNS (**Figures S7E and S7F**). Activation of this stress response program likely contributes to the broader transcriptional and translational remodeling following afatinib treatment. Together, these findings indicate that afatinib selectively represses YAP1 translation while having only limited effects on the translation of most other rG4-containing transcripts.

## DISCUSSION

In this work, we report that the covalent EGFR inhibitor afatinib reversibly binds to an rG4 structure in the YAP1 mRNA and suppresses translation of YAP1 in cells independent of EGFR expression context. This observation, supported by a high throughput SPRi-SMM screen and detailed biochemical and functional analysis, provides evidence that small molecules targeting structured domains within mRNAs, either intentionally or serendipitously, can modulate levels of proteins thought to be recalcitrant to pharmacological inhibition such as YAP1. RNA G-quadruplexes present a molecular recognition environment fundamentally distinct from ATP-binding pockets, suggesting that Afatinib itself possesses structural features capable of mediating productive interactions with both proteins and folded RNAs. Our observations support the emerging concept that clinically approved protein-targeted drugs may also possess previously unrecognized RNA-binding activities, consistent with other reports. [1, 43].

These data support a nuanced relationship between affinity and activity. Comparing *in vitro* translation data shown in **Figure 4A** with SPR and CD data (**Table 2** reveals that while compound **24** does not have the highest affinity for YAP1 rG4, it is the most effective translation inhibitor. This suggests that affinity for RNA alone does not completely explain activity and that other factors such as residence time, cellular uptake, solubility, other binding events, or stabilization of a specific translationally repressive conformation may contribute to functional efficiency. However, the fact that biological activity depends on the presence of a G4-forming sequence, coupled with SAR studies, suggests that translation inhibition results from a direct interaction with YAP1 rG4 rather than from nonspecific effects on translation or kinase inhibition. Importantly, suppression of YAP1 protein in SW620 cells, which lack detectable EGFR expression, further supports this distinct mechanism. In EGFR positive HCC827 cells, Afatinib also induced a dose-dependent decrease in YAP1 protein expression (**Figure 4D**). The magnitude of suppression appears similar to that observed in SW620 cells, consistent with the possibility that both mechanisms contribute simultaneously: inhibition of EGFR activity/signaling being the primary mechanism of action and suppression of YAP1 a weaker and secondary effect. EGFR protein expression is not affected by treatment with afatinib or other analogs, **Figure S5**). Compounds **17** and **24**, which lack the ability to covalently modify EGFR or have significantly weaker activity against the protein, also remained active in HCC827 cells and induced substantial YAP1 suppression at higher concentrations. Together these observations indicate that compounds **3**, **17**, and **24** interact with the rG4 structure present in the 5’ UTR, independent of the level of EGFR expression. Furthermore, the dose-dependent decrease in YAP1 protein expression does not appear to be a consequence of cell death or, consequently, of a low total protein yield, since Afatinib and its two analogs did not exhibit significant cytotoxicity at 24 h within relevant concentrations (**Figure S8**). Importantly, the concentrations where afatinib modulates YAP1 expression are significantly higher than those required for EGFR inhibition, and more work is needed to determine the relevancy of this effect for *in vivo* pharmacology.

Ribo-seq experiments also indicated significant decreases in ribosome occupancy throughout the YAP1 transcript (rather than pausing at a specific location) in both EGFR positive and negative cells (**Figures 5A and 5B**). In addition, YAP1 TE was decreased in both cases, highlighting that the mechanism of YAP1 modulation is distinct from EGFR. Furthermore, this effect was not observed globally across other transcripts previously reported to contain 5′ UTR rG4s (**Figures 5E and 5F**), indicating that afatinib does not broadly repress translation of other putative rG4-containing mRNAs. Together with biochemical, *in vitro* translation, and protein expression data from EGFR positive and negative cell lines, these findings support the existence of a kinase-independent mechanism involving direct modulation of the YAP1 transcript through binding to the regulatory rG4 structure in the 5′ UTR, albeit at significantly higher concentrations than are required to inhibit EGFR.

Collectively, our findings uncover a previously unrecognized mechanism by which afatinib regulates gene expression at the level of translation. Beyond its established role and clinical use as an EGFR inhibitor, Afatinib selectively suppresses YAP1 translation in both EGFR-positive and EGFR-negative cell lines, identifying YAP1 translational regulation as a potential therapeutic vulnerability. Future studies may indicate new chemical matter capable of suppressing YAP1 translation without the potentially negative consequences of kinase inhibition, identify cancers where EGFR and YAP1 inhibition would be pharmacologically synergistic, or identify compounds with improved potency and/or selectivity towards the YAP1 mRNA. More broadly, the strategy of using high throughput SPRi-SMM experiments to screen or investigate drug-RNA interactions is likely to be a powerful method for rapidly and quantitatively assessing the ability of compounds to bind to structured RNA targets. Functional genomic studies have identified many proteins and mutations that drive human disease, however most potential drug targets of interest to medicinal chemists are recalcitrant to small molecule targeting due to a well-defined hydrophobic binding pocket. Approaches such as those described above may offer a powerful opportunity to modulate such important, but challenging, drug targets through translational inhibition. Finally, chemical inhibition of YAP1 translation by targeting a structured region within the 5′ UTR may offer a unique strategy to modulate an intractable but clinically important target within the Hippo-YAP pathway, with implications for drug repurposing or the development of mechanistically new anticancer chemotherapeutics.

## METHODS

### Circular dichroism (CD) for structure characterization and thermal stabilization for ΔT_m_ Determination

The structure characterization and thermal stabilization of the *YAP1* rG4 RNA was conducted utilizing a CD spectrometer (JASCO 1500, USA). To visualize the change in structure in RNA, 5 µM of *YAP1* rG4 (5′-CGCAGGGCGGGGGCGGAGGCGCCGGGGCGGG-3′) was annealed in running buffer (10 mM Tris pH 7.0, 100 mM KCl or 100 mM LiCl) at 90°C for 5 min, followed by snap cooling on ice and incubating for 10 min, and let the sample stand at room temperature for 15 min. Following this experiment, the *YAP1* mRNA was annealed in running buffer and various concentrations (keeping 5 µM RNA and 5% DMSO in each sample) ranging from 0 mM to 100 mM KCl to determine the optimal concentration for the structural formation of the rG4.

To determine the thermal stabilization of the rG4 in the presence or absence of compounds, the RNA (buffer: 100 mM Tris pH 7.0, 1 mM KCl) was heated gradually from 20°C to 90°C to obtain a melting curve. All spectra were scanned from a range of 230 nm to 320 nm in triplicate respectively. Using GraphPad Prism 10, the change in melting temperature at 265 nm (ΔT_m_ in °C) was calculated by fitting the triplicate dataset.

### Surface plasmon resonance imaging (SPRi)

To perform a high-throughput screening for YAP1 RNA, an SPRi instrument (PlexArray HT, Plexera, USA) was used to monitor the whole procedure in real-time. In brief, the gold surface of the SPRi chip was chemically modified with diazirine-terminated polymers, as previously reported [39, 44]. The compound library was prepared as 10 mM standard DMSO solutions in 384-well plates. Then the microarray printing was conducted by using a robotic microarrayer (Arrayjet, UK), and the printed compounds were covalently immobilized on the SPRi chip surface via UV photo-crosslinking (365 nm, 15 min). In parallel, YAP1 rG4 RNA was folded and diluted in the running buffer (10 mM Tris, pH7.0, 100 mM KCl, 0.005% Twteen-20). Then, 5 µM of the RNA was injected into the flow cell at 1 µL/s with 250 s association and 300 s dissociation. Finally, the kinetic binding curves were extracted from the imaging data and analyzed by Plexera SPR Data Analysis Module software (Plexera, USA). Compound showing a binding level >3X standard deviation (SD) from the mean signal and a regeneration rate >90%, were considered as hits.

### Surface plasmon resonance (SPR) for K_D_ determination

To validate the binding between hit compounds and RNA target, a traditional SPR approach was also used for dissociation constant (K_D_) determination. The SPR experiments were carried out using a BIAcore 3000 instrument (Cytiva, USA) by immobilizing the RNA target and flowing small molecule solutions. Before starting, the whole microfluidic system was thoroughly rinsed by priming 50% (v/v) RNase Zap solution and RNase-free water to avoid RNA degradation during the experiment. Then, the actual experiment was performed by using a G4-selective running buffer (10 mM Tris, pH 7.0, 100 mM KCl, 0.005% Tween 20, 5% DMSO). At a flow rate of 5 µL/min, a CM5 chip surface containing two flow-cells (Fc1 and Fc2) was activated (0.4 M EDC and 0.1 M NHS) for 10 min and then covalently coupled with streptavidin (SA, 200 µg/mL in 10 mM sodium acetate buffer, pH 4.5) for another 20 min. After SA immobilization, the chip surface was chemically quenched (1 M ethanolamine, pH 8.5) for 10 min and regenerated (10 mM NaOH) for 2 min. Next, biotin labeled YAP1 RNA was diluted at 5 µM and folded as previously mentioned. Then the RNA sample was injected into Fc 2 for 30 min while Fc1 was left blank as reference channel.

To detect small molecule binding, a flowrate of 25 µL/min was used to avoid mass transfer effect. For each injection, the compound solution (50 µL) was applied to both Fc1 and Fc2 for 120 s association, followed by 200 s dissociation. In addition, 1 M KCl or 10 mM NaOH was injected for 1 min to regenerate the surface if necessary. The real-time binding curves were recorded by referencing the blank channel (Fc2-Fc1). To measure the K_D_, compound solutions with a serial dilution were injected successively. The binding affinity (K_D_) value was calculated by fitting the binding curves based on Langmuir 1:1 binding model in BIAevaluation v4.0 software (Cytiva, USA) and GraphPad Prism v10.0 (Dotmatics, USA).

### Cell culture and treatment

HCC827 (EGFR positive) and SW620 (EGFR negative) cells were purchased from ATCC and were maintained at 37°C with an atmosphere of 5% CO_2_ in RPMI 1640 supplemented with 10% fetal bovine serum, 2 mM L-glutamine, 100 IU/ml penicillin and 0.1 mg/ml streptomycin. Cells were seeded into 6-well plates at 0.5 million cells/well 24h prior to each compound treatment to allowed them to attach the bottom well surface. The following day, media was removed and fresh media (3 mL) containing compound or DMSO (0.1% final) was added to each well. For dose-response analysis, 2-fold serial dilutions of compounds were prepared in pure DMSO (from 0.16 to 20 µM final) and 3 µL (1000X, DMSO) each dilution point were added to the dedicated well. Cells were incubated at 37°C for 24h before protein extraction. For the time-course experiment, cells were incubated in the presence of 5, 10 or 20 µM of compound or DMSO (0.1% final) for 3, 6, 12, 24 and 48 h prior protein extraction. Additionally, cell viability was measured using an MTT assay performed in 96-well plate according to manufacturing procedure (CyQUANT™ MTT Cell Proliferation assay kit, ThermoFisher Scientific). Briefly, cells were seeds at a density of 10,000 cells per well to reach optimal confluency in 24 h. Following incubation with compound (10-fold serial dilutions prepared in pure DMSO from 0.01 nM to 100 µM, 0.1% DMSO final), medium was removed and replaced by 100 µL of phenol-red free fresh medium, then 10 µL of MTT solution (12 mM in PBS) was added to each well. Cells were incubated at overnight at 37°C, after which time 100 μL of SDS-HCl solution was added to each well with mixing thoroughly. Following a 12 h incubation at 37°C and mix each sample by pipetting up and down, the absorbance was measured at 570 nm using a BioTek Synergy 2 Microplate Reader and data were normalized to DMSO controls.

### Plasmid construction

To construct the plasmid pYAP1-G4-FL, which encodes the 402-nucleotide transcript, we received the 426 bp g-block from IDT which contains 402 bp of YAP1 5′ UTR with HindIII and BamH1 tailed at 5′ and 3′ respectively. The g-block was amplified by two specific primers: forward primer (5′-ATATATAAGCTTCTCAGTCGGGCGCAG −3′) and reverse primer (5′-ATATATGGATCCGGCTTCTGCCTCCC −3′) and purified by gel electrophoresis. This amplified product was digested with HindIII and BamH1 and purified by gel electrophoresis. In ligation, we ligated the gel-purified fragments at the HindIII and BamH1 site and inserted into the HindIII and BamH1 digested linear pT7-CMVtrans-FFLuc-polyA vector (Addgene 101156). We confirmed positive clones for the full length of the insert by DNA sequencing. To construct pDHX15-G4-Del-FL, the control plasmid encoding the transcript YAP1-G4-Del-FL, we deleted the 29 base pairs of the YAP1 5′ UTR, including the G-quadruplex-forming sequence. The 398 bp g-block from IDT contains 374 bp of YAP1 5′ UTR with HindIII and BamH1 tailed at 5′ and 3′ respectively. To construct pYAP1-G4-Mut-FL, the mutant control plasmid encoding the transcript YAP1-G4-Mut-FL, we mutated one guanine from each tract to an adenosine in the G-quadruplex-forming sequence. The g-block was amplified by specific primers and ligated into the linear pT7-CMVtransFFLuc-polyA vector as described above. We sequenced all the constructs to confirm the presence of the intended changes.

### *In vitro* transcription

The plasmids pYAP1-G4-FL, pYAP1-G4-Del-FL, and pYAP1-G4-Mut-FL which encode the transcripts for YPA1-G4-FL, YAP1-G4-Del-FL, and YAP1-G4-Mut-FL respectively were constructed as described above. The plasmids were then linearized at the 3′ end using Btgz, and linearized plasmids were used as a template for in vitro transcription. The 5′-capped transcripts were synthesized in vitro using mMessage mMachine T7 (ThermoFisher Scientific), followed by incubation with DNase for 15 min at 37°C to remove the template DNA. Then, all the transcripts were purified using Monarch RNA Cleanup Kit (NEB). The concentration was determined using a Nanodrop OneC (ThermoFisher Scientific). Integrity and size of each transcript was confirmed using a 1% agarose gel.

### *In vitro* translation and luciferase assay

*In vitro* translation of YPA1-G4-FL, YAP1-G4-Del-FL, and YAP1-G4-Mut-FL transcripts in the presence of compounds 3, 4, 5, 7, 8, 10, 11, 12, 17, 18, 19 and 24 presented in **Figure S4**. were carried out in a cell-free translation system of rabbit reticulocyte lysates (Promega) following manufacturer’s protocol. Briefly, 500 ng of YPA1-G4-FL, YAP1-G4-Del-FL, and YAP1-G4-Mut-FL transcripts were folded by heating at 90°C for 3 min then slowly cooling down to room temperature for 1 h. Next compounds were added into the folded RNA and incubated for 15 min at room temperature. Samples incubated with 5% DMSO were used as a control. The in vitro translation was carried out by adding the reticulocyte lysate into the samples followed by incubation at 30°C for 90 min. The firefly luciferase activity was measured using luciferase assay reagent (Promega) according to manufacturer’s protocol on a Synergy Mx microplate reader (BioTek).

### Protein extraction

Following incubation with compound from 3 to 48 h, old medium was removed and the adherent cells were washed with 1 mL cold PBS. After aspirating off the PBS, cells were lysed on ice using 300 μL of RIPA buffer (Invitrogen) and the 6-well plate was incubated on ice for 5 min under gentle shaking. After incubation with lysis buffer, cells were scraped and lysates were collected on 1.5 mL eppendorf tubes and stored on ice. Lysates were then centrifuged for 15 min (4°C, 14,000 g) to pellet cell debris. Supernatants containing proteins were carefully collected, transferred to new clean eppendorf tubes for each sample and stored at −20°C freezer for short term storage prior to western blot experiment. Protein concentrations were determine using Pierce™ BCA Protein Assay Kits (ThermoFisher Scientific) following manufacturing procedure.

### Western Blot

Samples were first prepared for protein electrophoresis (Denaturing electrophoresis SDS-PAGE) in the appropriate sample buffer, such that the final concentration of the sample buffer is 1X. Each sample reaction was prepared as follows:

| **Reagent** | **Reduced sample** |
|---|---|
| **Protein sample** | x μL corresponding to **1 μg** |
| **SDS/LDS sample buffer (4X)** | 2.5 μL (1X final) |
| **Reducing agent DTT (10X)** | 1 μL (500 μM final) |
| **MilliQ water** | to 10 μL |
| **Total volume** | **10 μL** |

Each sample reaction tube was heat at 75°C for 10 min to denature the protein. Then samples were immediately loaded onto precasted NuPAGE™ Bis-Tris Mini Protein Gels, 4–12%, 1.0–1.5 mm (ThermoFisher Scientific, #N0322PK2). The gel was run in 1X MES-SDS running buffer for 45 min, 150 V until the Bromophenol blue reaches the bottom. Protein ladder used: Precision Plus Protein™ Dual Xtra Prestained Protein Standards, 2 to 250 kDa (BioRad, #1610377). The gel was first rinsed in deionized water for 5 min prior to the transfer step from the gel to the PVDF membrane that was performed using the iBlot 3 Western Blot Transfer System (ThermoFisher Scientific, #IB34002) following the manufacturer instructions (Medium molecular weight, 7 minutes, low cooling). The PVDF membrane was incubated in TBS Tween, 5% milk for 1 h at room temperature to saturate unspecific binding sites prior to incubation with primary antibody. After a wash step in TBS Tween 1X, 5 min, 3 times to remove the blocking buffer, the membrane was incubated with the primary antibody overnight at 4°C under gentle agitation. All primary antibodies were 1:1000 diluted in TBST buffer with 5% Milk. The list of the primary antibodies used is indicated below:

| **Target protein** | **Reactivity and Species** | **Supplier and Reference** |
|---|---|---|
| **YAP1 [EP1674Y]** | Human, Recombinant Rabbit Monoclonal | Abcam (ab52771) |
| **EGFR [EP38Y]** | Human, Mouse, Rat, Recombinant Rabbit Monoclonal | Abcam (ab52894) |
| **GAPDH [EPR16891] Loading Control** | Human, Mouse, Rat, Recombinant Rabbit Monoclonal | Abcam (ab181602) |
| **CTGF (230324B12)** | Human, Recombinant Rabbit Monoclonal | ThermoFischer Scientific (82976-1-RR) |
| **Phospho-YAP1 (Ser127) (3F3)** | Human, Recombinant Rabbit Monoclonal | ThermoFischer Scientific (MA5-33207) |
| **Phospho-EGFR (Tyr1068) (SD2055)** | Human, Recombinant Rabbit Monoclonal | ThermoFischer Scientific (MA5-42450) |

After overnight incubation, the membrane was gently washed with 1X TBST, 5 min, 3 times to remove the primary antibody before incubation with the secondary antibody for 1 h at room temperature (Goat HRP conjugated Anti-Rabbit Polyclonal IgG antibody, Abcam # ab288151). The secondary antibody was prepared freshly in TBS Tween, 5% Milk, diluted 1/10000. After washing the membrane again with TBST 1X, 5 min, 3 times to remove the secondary antibody, the membrane was incubated 1 min with the chemiluminescent substrate using the kit SuperSignal™ West Pico PLUS (ThermoFisher Scientific, #34580). Procedure: Mix an equal volume of ECL substrate (brown bottle, careful it is sensitive to light) with Enhancer reagent (white bottle). Prepare enough to cover the membrane. Protein detection was performed using a CCD camera-based imaging system (chemiluminescent detection method, automatic). The quantification of each band intensity was performed using ImageJ software, following invert mode application and background subtraction.

### Preparation of Ribo-seq libraries

Cells were treated for 24 h with DMSO or 20 µM Afatinib before being harvested in Footprint Lysis Buffer (20 mM Tris, pH 8.0, 150 mM KCl, 5 mM MgCl_2_, 1 mM DTT, 1% (v/v) Triton X-100, 0.1 mg/mL cycloheximide). Lysates were digested for 15 min with 2 U of DNase I (Ambion) then clarified by centrifugation. 2.5 µg of total RNA were digested with 750 U RNase I (Invitrogen) for 1 h at 25 °C then layered on a sucrose cushion (20 mM Tris-Cl [pH 8.0], 150 mM KCl, 5 mM MgCl_2_, 0.5 mM DTT, 1 M sucrose) and centrifuged in a TLA100.3 rotor (Beckman Coulter) at 100,000 rpm for 1 h. The pellet was resuspended in 700 µL QIAzol Lysis reagent then RNA was extracted using the RNeasy Mini kit (Qiagen). Ribosome footprints were size-selected on 15% TBE-Urea gels (BioRad) by cutting between 25 and 40 nucleotides. Footprints were dephosphorylated using 10 U PNK (New England Biolabs) at 37°C for 1 h before ligating a pre-adenylated oligonucleotide adapter to the 3′ end at 37°C for 3 h with 100 U T4 RNA Ligase 2 truncated KQ (New England Biolabs). rRNAs were depleted using Human riboPOOL kit (siTOOLs Biotech) then the purified ligated footprints were reverse transcribed with 200 U SuperScript III (Invitrogen) at 55°C for 30 min. Finally, purified cDNAs were circularized with 50 U CircLigase I ssDNA Ligase (Biosearch Technologies) at 60°C for 3 h and the libraries were amplified with Phusion High-Fidelity DNA polymerase (Thermo Scientific).

### Ribo-seq data Analysis

Ribo-seq data were processed as previously described [45, 46]. Briefly, 3′-adapter (NNNNNNCACTCGGGCACCAAGGA) was trimmed off using skewer [47] and 4 random nucleotides included at the 5′ end of the RT primer (RNNNAGATCGGAAGAGCGTCGTGTAGGGAAAGAGTGTAGATCTCGGTGGTCGC/iSP18/TTCAGACGTGTGCTCTTCCGATCTGTCCTTGGTGCCCGAGTG) were removed. Trimmed reads were aligned to human ribosomal and non-coding RNA sequences using STAR [48]. Unmapped reads were then mapped to an hg19 reference genome assembly from UCSC. For each dataset, the offset of the A site from the 5′ end was calibrated using CDS start codons.

### Preparation of RNA-seq libraries

Phenol chloroform technique was used to extract total RNA from clarified lysates used for Ribo-seq libraries preparation. Libraries preparation and sequencing were performed by Quintara Biosciences (Bulk RNA-seq service, ribodepletion).

### RNA-seq data Analysis

RNAseq reads were mapped to an hg19 reference genome assembly from UCSC using STAR [48] and mapped reads were counted using HTSeq [49]. Differential translation efficiency gene analysis was performed as described before [41]. Specific translation efficiency was calculated as the ratio of ribosome footprints in the coding sequence to the corresponding RNA-seq counts.

## ASSOCIATED CONTENT

### Data Availability Statements

### Supporting Information

Supporting Information is available free of charge online. RNA sequencing data can be found at https://www.ncbi.nlm.nih.gov/sra under the accession number PRJNA1574528.

### Author Contribution

M. P. and M. Y. contributed equally to this work.

### Notes

The authors declare no conflict of interest.

## ACKNOWLEDGMENTS

This research was supported by the Intramural Research Program of the National Institutes of Health, National Cancer Institute (NCI), Center for Cancer Research (CCR) (Grants ZIABC011585 to J.S.S. and ZIABC012037 to C.W.), and start-up funds from the University of Michigan, Life Sciences Institute (to J.S.S.). We thank the members of the biophysics core (Dr Sergey G. Tarasov and Marzena Dyba) for providing the resources of biophysical studies.

## Notes

### Competing Interest Statement

The authors have declared no competing interest.

