## Supplemental Data for "Afatinib Suppresses YAP1 Translation Through Interactions with the 5′ UTR"


#### AUTHOR INFORMATION

##### Corresponding Author


**John S. Schneekloth, Jr.** — *Chemical Biology Laboratory, National Cancer Institute, National Institutes of Health, Frederick, MD 21702, United States*, and *Life Sciences Institute and Department of Biological Chemistry, University of Michigan, Ann Arbor, MI,* orcid.org**/**0000-0001-7459-783X, Email: jschneek@umich.edu


##### Authors


**Melanie Pernak** — *Chemical Biology Laboratory, National Cancer Institute, National Institutes of Health, Frederick, MD 21702, United States*

**Mo Yang** — *Chemical Biology Laboratory, National Cancer Institute, National Institutes of Health, Frederick, MD 21702, United States, Life Sciences Institute, University of Michigan, Ann Arbor MI, 48109,* orcid.org/0000-0002-8487-3866

**Sumirtha Balaratnam** — *Chemical Biology Laboratory, National Cancer Institute, National Institutes of Health, Frederick, MD 21702, United States*

**Emilien Orgebin** — *RNA Biology Laboratory, National Cancer Institute, National Institutes of Health, Frederick, MD 21702, United States*

**Sakinah Owens** — *Chemical Biology Laboratory, National Cancer Institute, National Institutes of Health, Frederick, MD 21702, United States*

**Jesse Spivey** — *Chemical Biology Laboratory, National Cancer Institute, National Institutes of Health, Frederick, MD 21702, United States*

**William J. Moore** — *Medicinal Chemistry Accelerator, National Cancer Institute, National Institutes of Health, Frederick, MD 21702, United States*

**Colin C. C. Wu** — *RNA Biology Laboratory, National Cancer Institute, National Institutes of Health, Frederick, MD 21702, United States*


#### Author Contribution

M. P. and M. Y. contributed equally to this work.

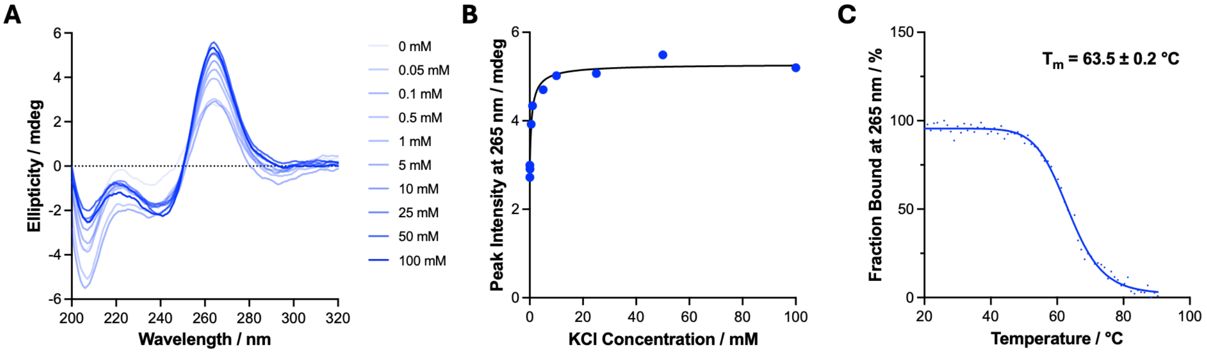


**Figure S1**. Characterization of YAP1 RNA G-quadruplex folding under different ionic conditions. Circular dichroism (CD) spectroscopy analysis of the YAP1 5′ UTR guanine-rich sequence under conditions promoting G-quadruplex formation. (**A**) CD spectra collected in the presence of increasing potassium ($K^+$) ion concentration to assess structural formation. (**B**) Quantitative analyzing potassium-induced folding of a parallel RNA G-quadruplex. (**C**) Thermal melting experiment was performed to evaluate the stability of the folded RNA structure under the 1 mM $K^+$ ion condition.

A

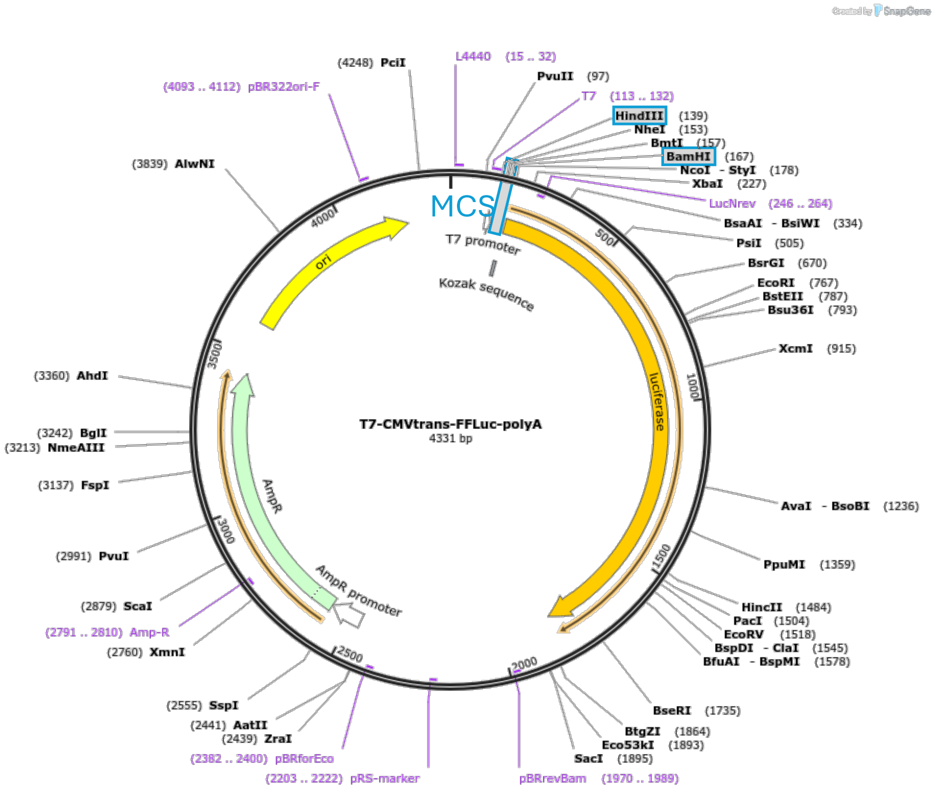


B

WT

ATATATAAGCTTCTCAGTCGGGCGCAGCCGCCGCCAGGGAAAAGAAAGGGAGGAAGGAAGGAACAAGAAAAGGAAAT
AAAGAGAAAGGGGAGGCGGGGAAAGGCAACGAGCTGTCCGGCCTCCGTCAAGGGAGTTGGAGGGAAAAAGTTCTCAG
GCGCCGCAGGTCCGAGTGCCTCGCAGCCCCTCCCGAGGCGCAGCCGCCAGACCAGTGGAGCCGGGGCGCAGGGCGGG
GGCGGAGGCGCCGGGGCGGGGGATGCGGGGCCGCGGCGCAGCCCCCCGGCCCTGAGAGCGAGGACAGCGCCGCCCGG
CCCGCAGCCGTCGCCGCTTCTCCACCTCGGCCCGTGGAGCCGGGGCGTCCGGGCGTAGCCCTCGCTCGCCTGGGTCA
GGGGGTGCGCGTCGGGGGAGGCAGAAGCCGGATCCATATAT

MUT

ATATATAAGCTTCTCAGTCGGGCGCAGCCGCCGCCAGGGAAAAGAAAGGGAGGAAGGAAGGAACAAGAAAAGGAAAT
AAAGAGAAAGGGGAGGCGGGGAAAGGCAACGAGCTGTCCGGCCTCCGTCAAGGGAGTTGGAGGGAAAAAGTTCTCAG
GCGCCGCAGGTCCGAGTGCCTCGCAGCCCCTCCCGAGGCGCAGCCGCCAGACCAGTGGAGCCGGGGCGCAGCGCGCC
GGCGGAGGCGCCGGCGCGGCGGATGCGGGGCCGCGGCGCAGCCCCCCGGCCCTGAGAGCGAGGACAGCGCCGCCCGG
CCCGCAGCCGTCGCCGCTTCTCCACCTCGGCCCGTGGAGCCGGGGCGTCCGGGCGTAGCCCTCGCTCGCCTGGGTCA
GGGGGTGCGCGTCGGGGGAGGCAGAAGCCGGATCCATATAT

DEL

ATATATAAGCTTCTCAGTCGGGCGCAGCCGCCGCCAGGGAAAAGAAAGGGAGGAAGGAAGGAACAAGAAAAGGAAAT
AAAGAGAAAGGGGAGGCGGGGAAAGGCAACGAGCTGTCCGGCCTCCGTCAAGGGAGTTGGAGGGAAAAAGTTCTCAG
GCGCCGCAGGTCCGAGTGCCTCGCAGCCCCTCCCGAGGCGCAGCCGCCAGACCAGTGGAGCCGGGGCGCA~~GCGCGCC~~
~~GGCGGAGGCGCCGGCGCGGCG~~GATGCGGGGCCGCGGCGCAGCCCCCCGGCCCTGAGAGCGAGGACAGCGCCGCCCGG
CCCGCAGCCGTCGCCGCTTCTCCACCTCGGCCCGTGGAGCCGGGGCGTCCGGGCGTAGCCCTCGCTCGCCTGGGTCA
GGGGGTGCGCGTCGGGGGAGGCAGAAGCCGGATCCATATAT

**Figure S2**. Design of YAP1 in vitro translation reporter constructs. (A) Location of the insert in between two restriction sites (in grey) for directional cloning using the T7 CMVTrans FFLuc-polyA plasmid. (B) Schematic representation of the reporter constructs used for in vitro translation assays. Wild-type (WT), mutant (MUT), and deletion (DEL) variants of the YAP1 5′UTR were cloned between the indicated restriction sites within the multiple cloning site (MCS) upstream of the firefly luciferase coding sequence. The WT construct contains the intact YAP1 rG4 sequence, whereas the MUT construct carries guanine substitutions designed to disrupt quadruplex formation and the DEL construct lacks the rG4-forming region. Box squares annotations indicate the location of mutated nucleotides and struck-through letters indicate the deleted rG4 region introduced during construct design.

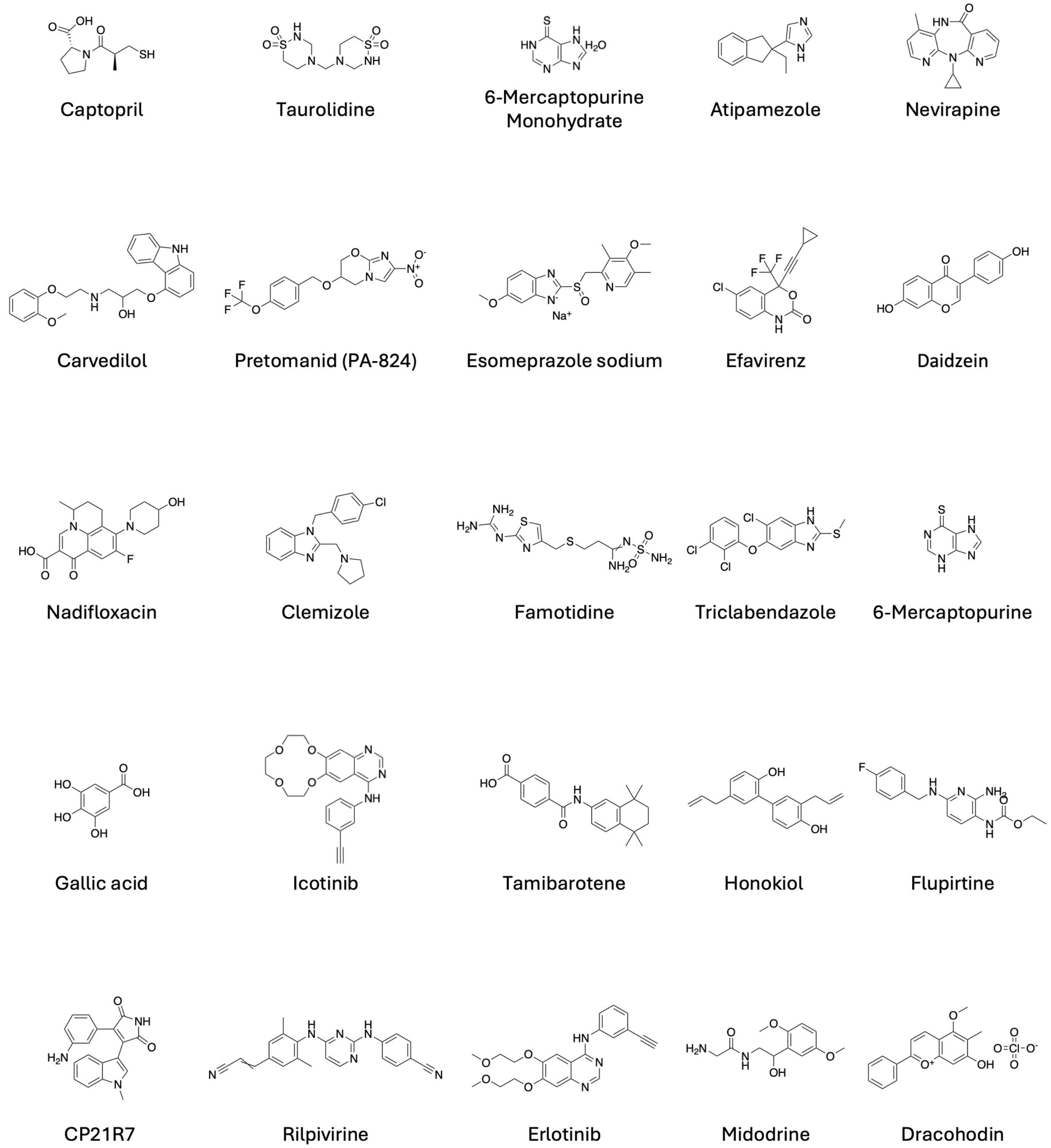


**Figure S3.** Chemical structures of the 25 hits from SPRi preliminary screening after 5 μM YAP1 rG4 injection.

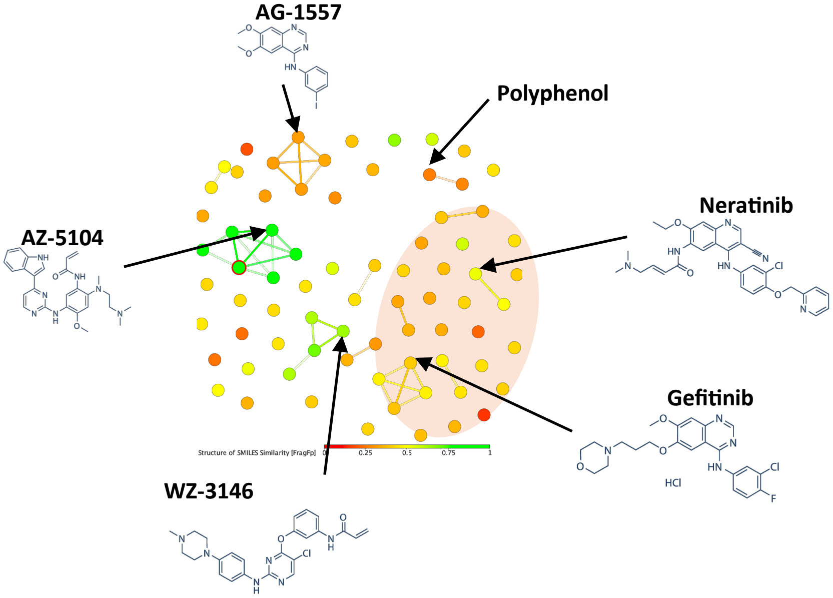


**Figure S4**. A structure-based chemical similarity clustering study of EGFR inhibitors generated using Data Warrior software. Chemical similarity analysis of FDA-approved and experimental EGFR inhibitors performed using Molsoft ICM software. Compounds were grouped according to structural similarity metrics and visualized by multidimensional clustering. EGFR inhibitors identified as YAP1 rG4 binders are highlighted in orange within the chemical space map. Representative compounds from major clusters, including EGFRi, AZ-5104, WZ-3146, Polyphenol, and AG-1557, are shown to illustrate structural diversity among screened molecules.

| **Manuscript #** | **Structure** | **SPR Titration** | **SPR Fitting curve** | **CD spectrum** |
| --- | --- | --- | --- | --- |
| **1** | 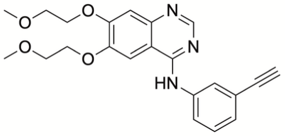 | 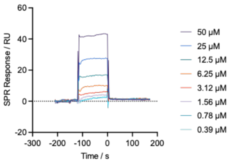 | 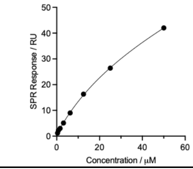 | 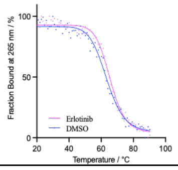 |
| **2** | 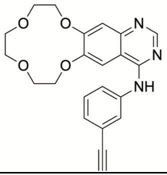 | 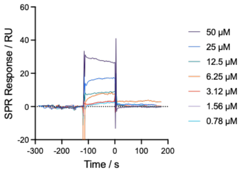 | 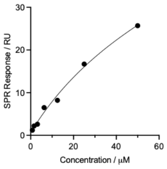 | 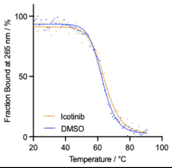 |
| **4** | 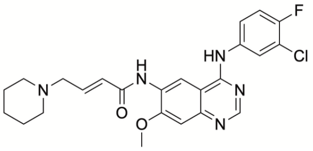 | 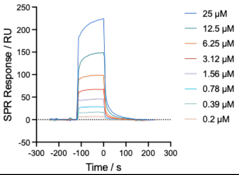 | 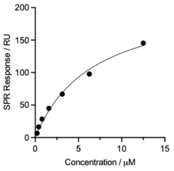 | 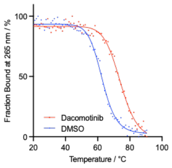 |
| **5** | 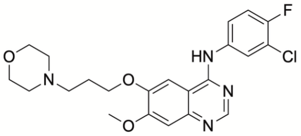 | 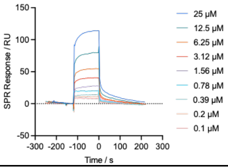 | 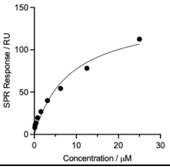 | 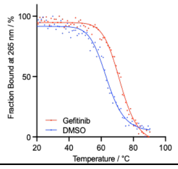 |
| **6** | 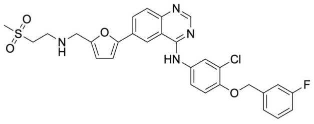 | No binding | N/A | 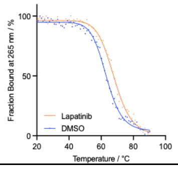 |
| **7** | 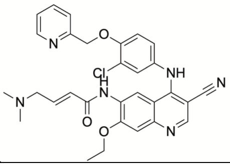 | 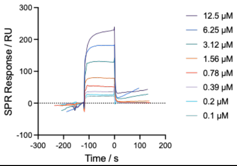 | 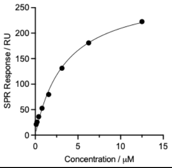 | 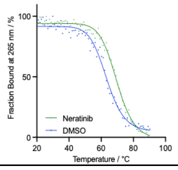 |
| **8** | 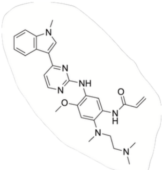 | 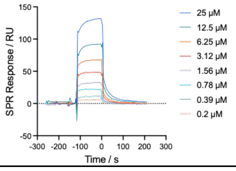 | 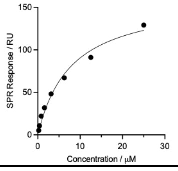 | 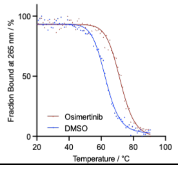 |
| **9** | 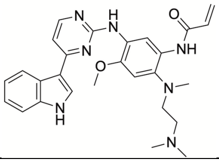 | 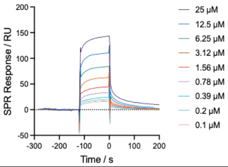 | 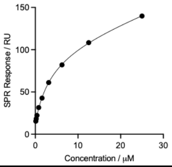 | 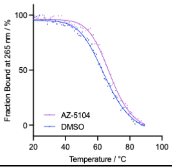 |

| | | | | |
|---|---|---|---|---|
| **10** | 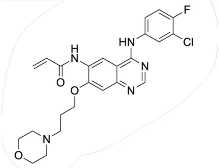  | 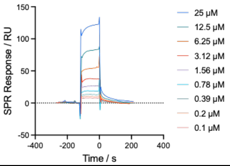  | 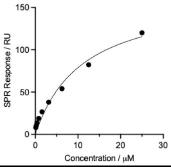  | 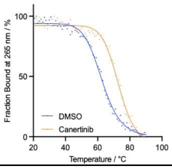  |
| **11** | 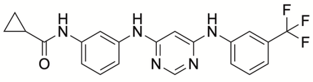  | 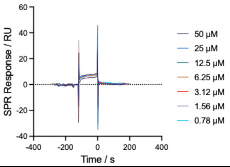  | 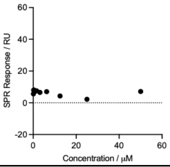  | 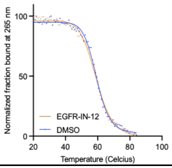  |
| **12** | 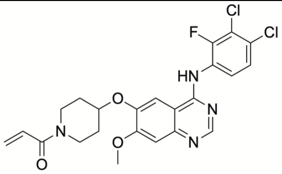  | 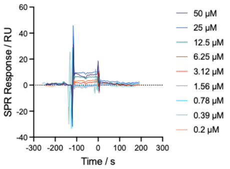  | 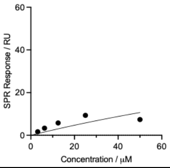  | 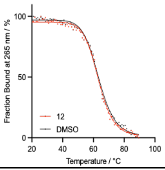  |
| **13** | 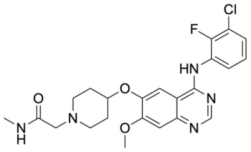  | 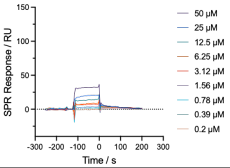  | 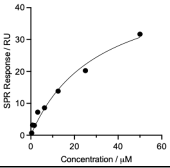  | 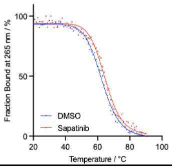  |
| **14** | 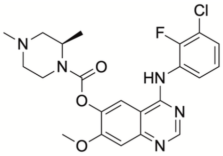  | 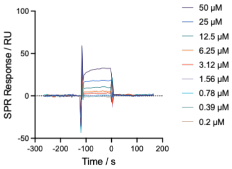  | 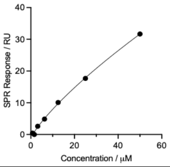  | 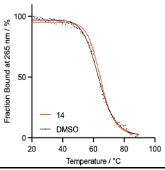  |
| **15** | 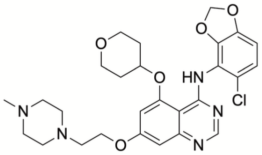  | 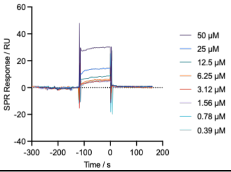  | 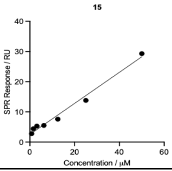  | 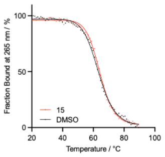  |
| **16** | 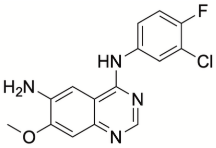  | 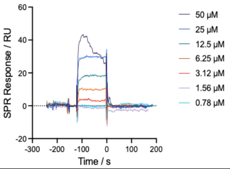  | 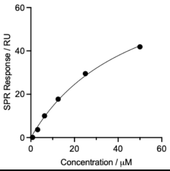  | 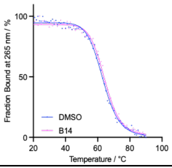  |

**Table S1.** SPR binding response and CD spectrum of EGFR inhibitors (FDA and non-FDA-approved) identified as hits binders to YAP1 rG4 mRNA during the screening campaign. Binding interactions were quantified by surface plasmon resonance (SPR), and effects on YAP1 rG4 structural stability were evaluated by circular dichroism (CD) spectroscopy. Compounds are organized according to manuscript identification number.

| Manuscript # | Structure | SPR Titration | SPR Fitting curve | CD spectrum |
| --- | --- | --- | --- | --- |
| **17** | 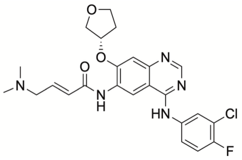 | 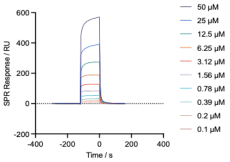 | 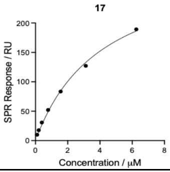 | 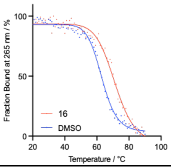 |
| **18** | 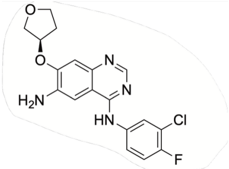 | 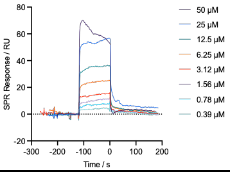 | 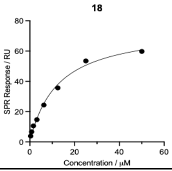 | 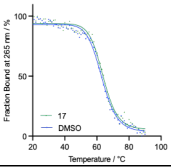 |
| **19** | 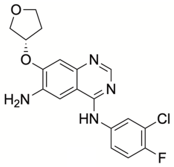 | 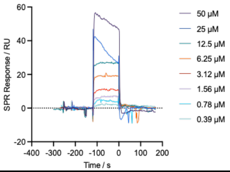 | 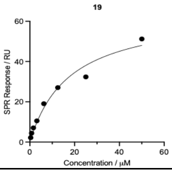 | 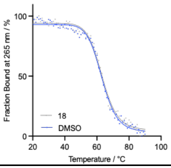 |
| **20** | 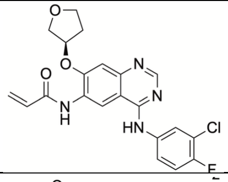 | 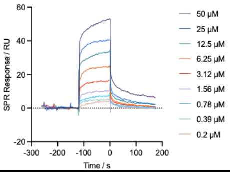 | 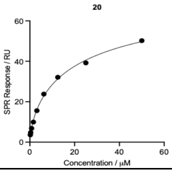 | 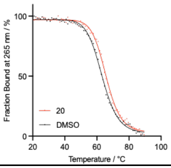 |
| **21** | 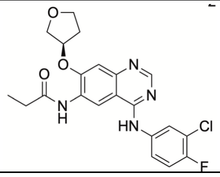 | 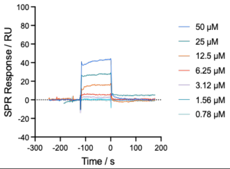 | 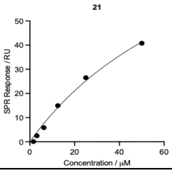 | 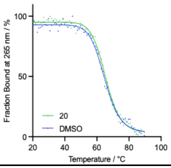 |
| **22** | 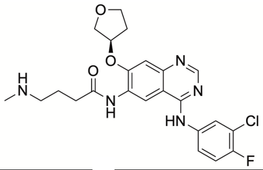 | 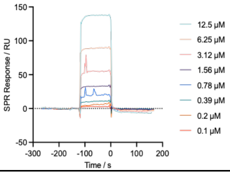 | 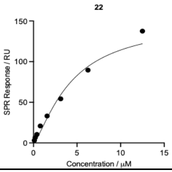 | 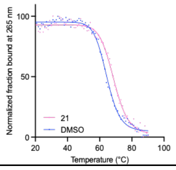 |
| **23** | 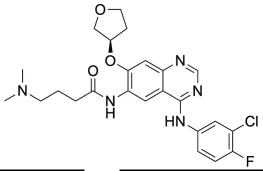 | 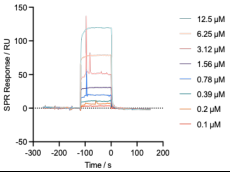 | 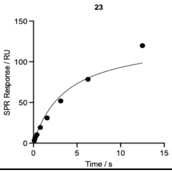 | 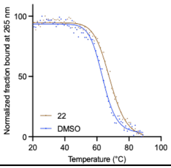 |
| **24** | 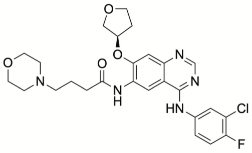 | 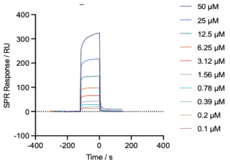 | 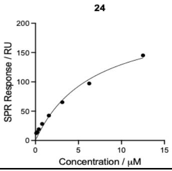 | 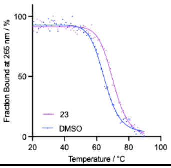 |

**Table S2.** SPR binding response and CD spectrum of Afatinib analogs (compound 3) synthesized for SAR study. Representative chemical structures, SPR titration curves, SPR fitting analyses, and CD spectra for Afatinib analogs evaluated against the YAP1 rG4. These data support the structure–activity relationship analysis presented in the main manuscript and identify structural features contributing to YAP1 rG4 recognition.

A

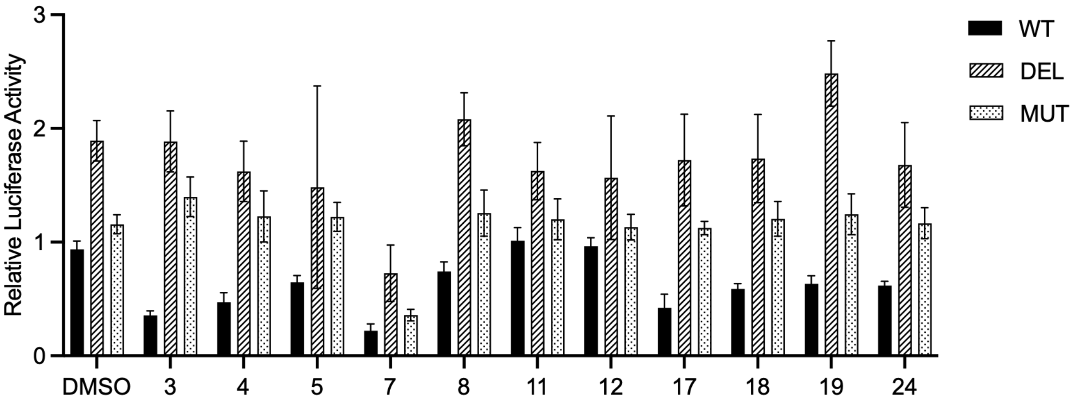


B

| | % Activity of translation | | | | | |
|---|---|---|---|---|---|---|
| | **WT** | **SD** | **MUT** | **SD** | **DEL** | **SD** |
| **DMSO** | 100 | 0 | 100 | 0 | 100 | 0 |
| **3** | 38.17 | 4.81 | 121.24 | 16.09 | 100.37 | 16.91 |
| **4** | 50.64 | 10.11 | 106.33 | 19.66 | 86.54 | 17.33 |
| **5** | 69.28 | 9.30 | 105.90 | 11.91 | 80.26 | 49.78 |
| **7** | 23.87 | 7.43 | 31.10 | 4.70 | 38.59 | 12.76 |
| **8** | 79.55 | 11.06 | 108.58 | 16.43 | 110.85 | 16.16 |
| **11** | 108.09 | 12.46 | 104.14 | 16.55 | 86.46 | 14.27 |
| **12** | 103.07 | 7.84 | 98.28 | 11.84 | 82.87 | 26.75 |
| **17** | 45.14 | 13.32 | 97.77 | 10.08 | 91.95 | 24.05 |
| **18** | 62.92 | 5.03 | 104.37 | 13.09 | 92.06 | 20.20 |
| **19** | 67.77 | 9.32 | 108.45 | 19.36 | 131.74 | 14.82 |
| **24** | 66.33 | 7.77 | 101.64 | 16.63 | 89.02 | 19.04 |

C

| Compound | $IC_{50}$ (µM) |
|---|---|
| [3] | 15.72 ± 4.33 |
| [17] | 18.10 ± 7.42 |
| [24] | 8.82 ± 1.89 |

**Figure S5**. Measurement of the *in vitro* translation activity of YAP1 mRNA reporter constructs following treatment with various compounds. (A) A single concentration of 25 µM of selected EGFR inhibitors, including Afatinib and analogs was used to report the translation activity of the YAP1 mRNA by quantifying the luciferase activity. Relative light units (RLU) values were normalized to vehicle-treated controls DMSO. The 11 compounds shown on this graph were selected based on their $K_D$ value <10 µM, reflecting varied affinity behaviors toward YAP1's rG4 depending on the nature of the compounds. Thus, compounds 4, 5, 7, 8 and 11 are FDA and non-FDA-approved EGFRi able to bind YAP1 rG4 by SPR. Compound 12 is a non-FDA approved EGFRi unactive on YAP1, used as a control. Compounds 17, 18, 19 and 24 are Afatinib [3] analogs, 17 and 24 are the best hits selected for further investigation, and 18 and 19 are weak binders. Data are presented as mean ± SD from 9 independent experiments. (B) Percentage of activity of translation of WT, MUT and DEL rG4 YAP1 mRNA constructs, in the presence of the 11 compounds. % Activity of translation were calculated using the formula %A= ($RLU_{sample}$/$RLU_{DMSO}$)*100. Each data set (WT, MUT or DEL) was normalized to its own vehicle-control DMSO value. Afatinib [3] and its two analogs [17] and [24] are highlighted. (C) $IC_{50}$ values derived from the dose-responses curves for compound [3], [17] and [24] in the YAP1 in vitro translation assay shown in Figure 4A. IC50 values were calculated by nonlinear regression using the “[Inhibitor] vs. response – Three parameters” model in GraphPad Prism 11.1.0 (218).

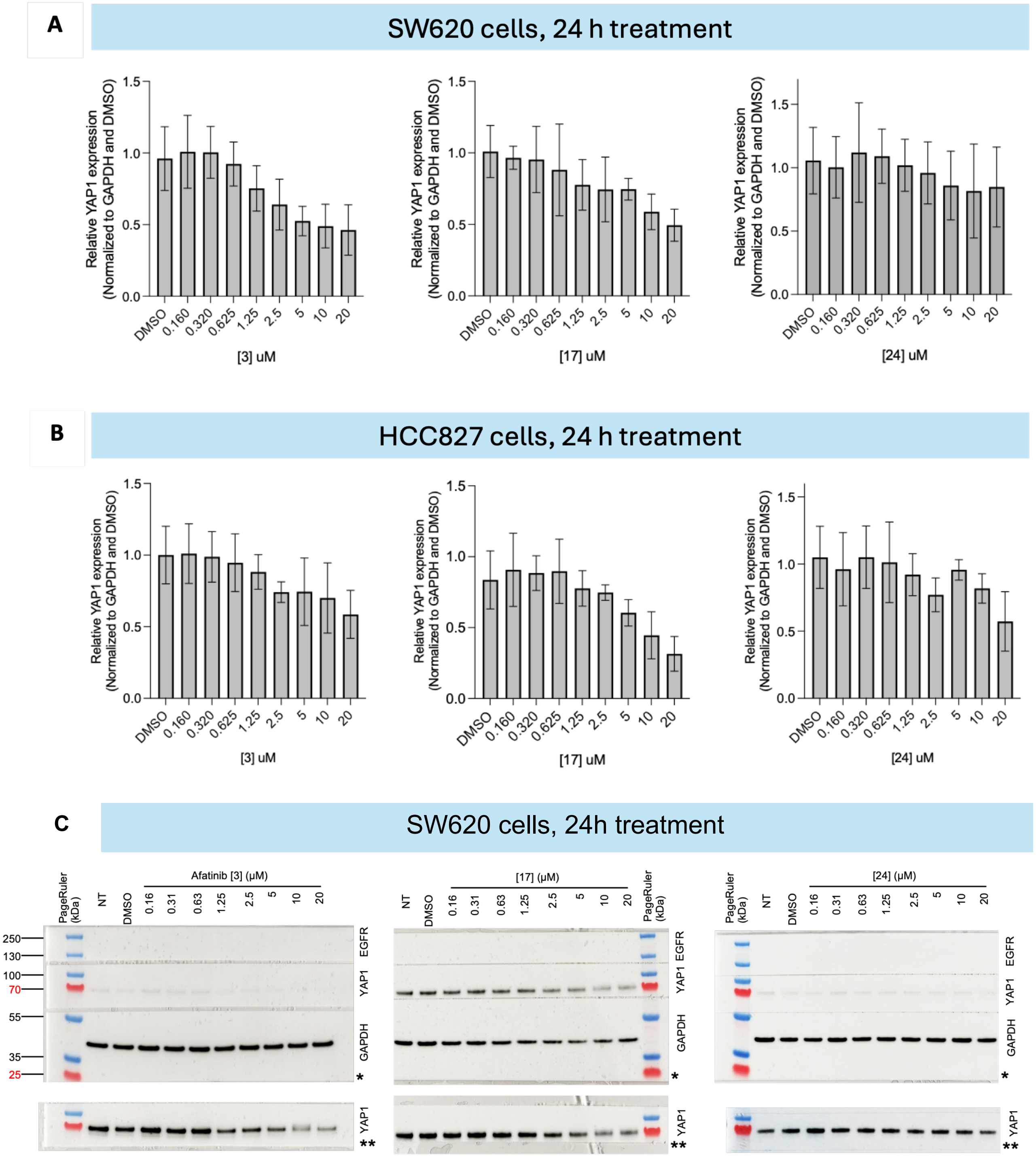

A
SW620 cells, 24 h treatment
Relative YAP1 expression (Normalized to GAPDH and DMSO)
0.0 0.5 1.0 1.5
DMSO 0.160 0.320 0.625 1.25 2.5 5 10 20
[3] uM
Relative YAP1 expression (Normalized to GAPDH and DMSO)
0.0 0.5 1.0 1.5
DMSO 0.160 0.320 0.625 1.25 2.5 5 10 20
[17] uM
Relative YAP1 expression (Normalized to GAPDH and DMSO)
0.0 0.5 1.0 1.5
DMSO 0.160 0.320 0.625 1.25 2.5 5 10 20
[24] uM
B
HCC827 cells, 24 h treatment
Relative YAP1 expression (Normalized to GAPDH and DMSO)
0.0 0.5 1.0 1.5
DMSO 0.160 0.320 0.625 1.25 2.5 5 10 20
[3] uM
Relative YAP1 expression (Normalized to GAPDH and DMSO)
0.0 0.5 1.0 1.5
DMSO 0.160 0.320 0.625 1.25 2.5 5 10 20
[17] uM
Relative YAP1 expression (Normalized to GAPDH and DMSO)
0.0 0.5 1.0 1.5
DMSO 0.160 0.320 0.625 1.25 2.5 5 10 20
[24] uM
C
SW620 cells, 24h treatment
Afatinib [3] (µM)
PageRuler (kDa) NT DMSO 0.16 0.31 0.63 1.25 2.5 5 10 20
250
130
100
70
55
35
25
EGFR
YAP1
GAPDH
*
YAP1
**
[17] (µM)
NT DMSO 0.16 0.31 0.63 1.25 2.5 5 10 20 PageRuler (kDa)
EGFR
YAP1
GAPDH
*
YAP1
**
[24] (µM)
PageRuler (kDa) NT DMSO 0.16 0.31 0.63 1.25 2.5 5 10 20
EGFR
YAP1
GAPDH
*
YAP1
**

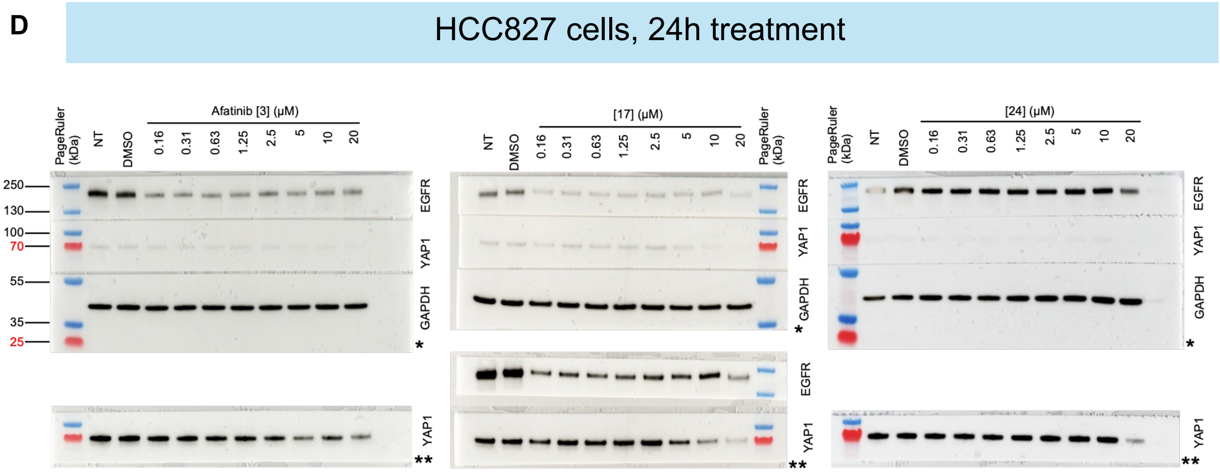



**Figure S6. Dose-dependent effects of Afatinib (3) and its analogs 17 and 24 on EGFR and YAP1 protein expression in SW620 (EGFR−) and HCC827 (EGFR+) cells.** Histograms dose–responses showing the effects of compound 3, 17 and 24 on protein expression in SW620 cells (A) and HCC827 cells (B). Uncropped Western blot images corresponding to the immunoblots shown in Figure 4 for SW620 cells (C) and HCC827 cells (D). Protein levels were normalized to the corresponding GAPDH loading control. The histograms show the quantification of EGFR and YAP1 protein levels from the Western blots shown in the corresponding panels of Figure 4C, 4D, S6C and S6D. *Full membrane, original exposure. **The indicated membrane portion was re-imaged under optimized exposure conditions to improve visualization of EGFR and YAP1.

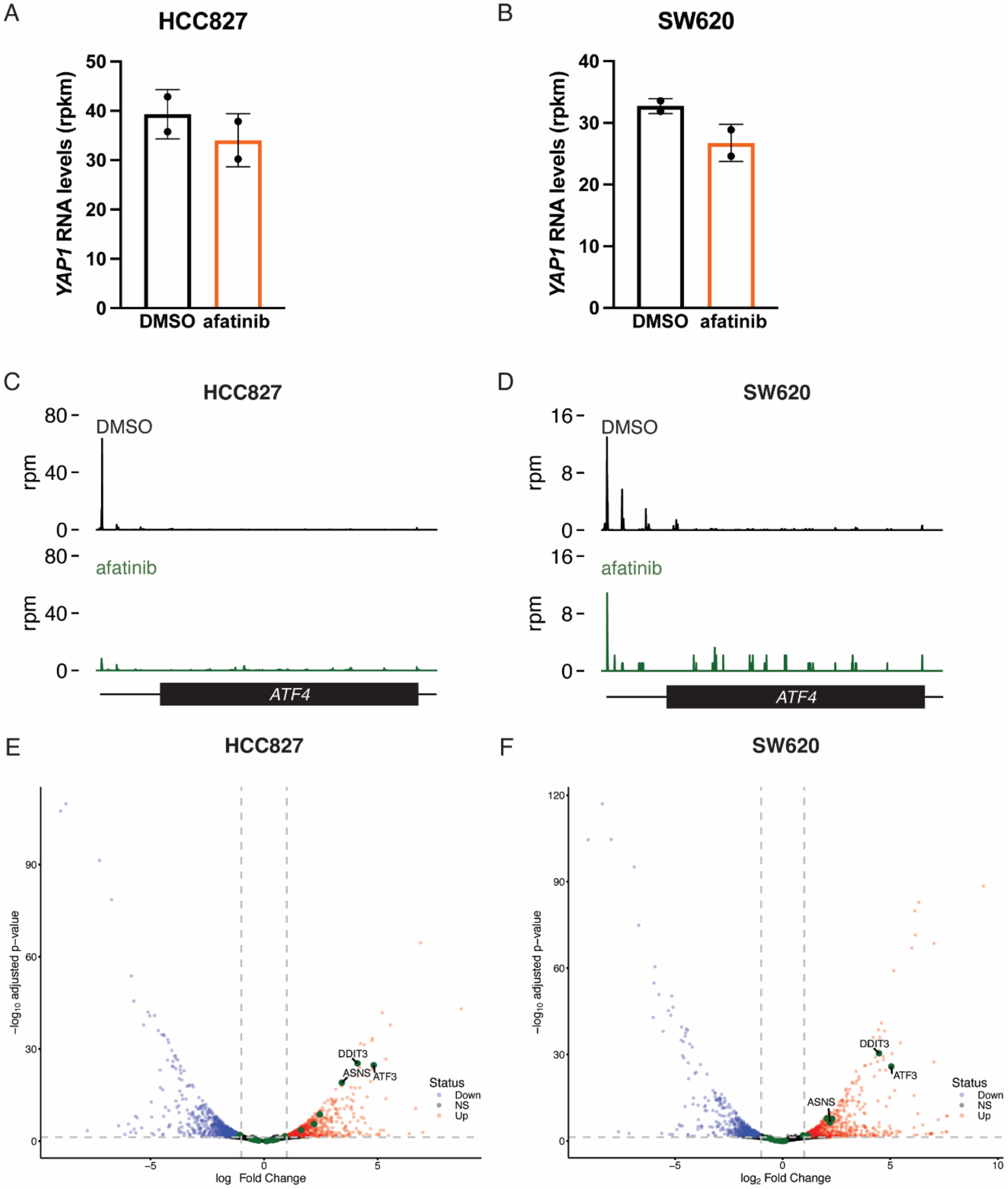



**Figure S7.** Afatinib treatment induces subsequent integrated stress response (ISR) pathway activation. (A-B) RNA-seq analysis of YAP1 mRNA abundance (rpkm) following 24 h of Afatinib treatment. (C-D) Representative ribosome footprints across the *ATF4* transcript in HCC827 (C) and SW620 (D) cells following 24 h of Afatinib treatment. (E-F) Volcano plot analysis of the transcriptional response to 24 h of afatinib treatment in HCC827 (C) and SW620 (D) cells. Genes significantly upregulated are highlighted in red, genes significantly downregulated in blue, canonical ATF4 target genes in green.

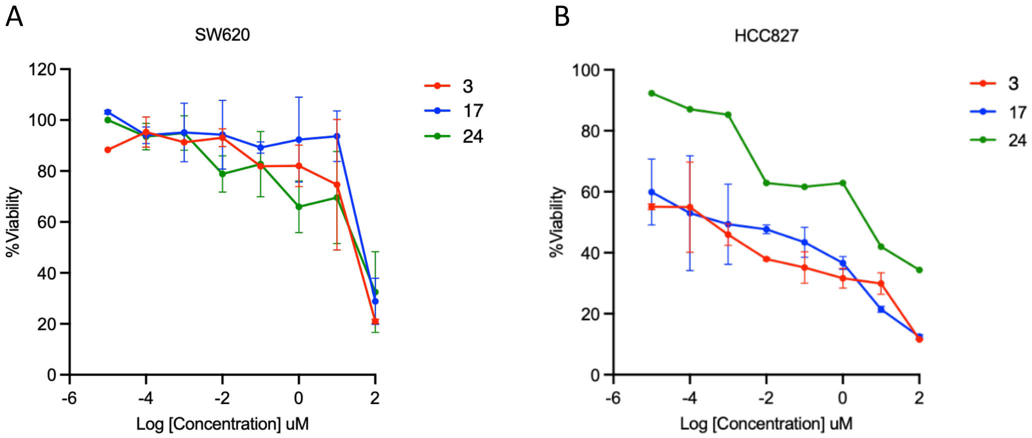



**Figure S8.** Cytotoxicity evaluation of Afatinib (**3**), compound **17** and **24**, by MTT assay following 24 h treatment of (A) SW620 cells and (B) HCC827 cells. Cells were treated with eight increasing concentrations of compound **3**, **17** and **24** from $1x10^{-5}$ to 100 µM (10-fold dilution).

### Chemical synthesis

#### Commercial compounds

Commercial compounds were purchased and used without purification after purity was assessed by LC/MS. Suppliers and product numbers are listed below.

| Name on manuscript | CAS Number | Chemical commercial supplier |
| --- | --- | --- |
| 1 | 183321-74-6 | NCI/DCTD/DTP* |
| 2 | 610798-31-7 | MCE** (cat# HY-15164) |
| 3 | 850140-72-6 | NCI/DCTD/DTP |
| 4 | 1110813-31-4 | NCI/DCTD/DTP |
| 5 | 184475-35-2 | NCI/DCTD/DTP |
| 6 | 231277-92-2 | NCI/DCTD/DTP |
| 7 | 698387-09-6 | NCI/DCTD/DTP |
| 8 | 1421373-65-0 | NCI/DCTD/DTP |
| 9 | 1421373-98-9 | MCE (cat# HY-B0793/CS-5192) |
| 10 | 267243-28-7 | NCI/DCTD/DTP |
| 11 | 879127-07-8 | MCE (cat# HY-17499/CS-0009241) |
| 12 | 1092364-38-9 | NCI/DCTD/DTP |
| 13 | 848942-61-0 | NCI/DCTD/DTP |
| 14 | 1626387-80-1 | Selleckchem (S7971) |
| 15 | 379231-04-6 | MCE (cat# HY-10234) |
| 16 | 179552-75-1 | AmBeed (cat# A200880) |
| 17 | 945553-91-3 | ChemScene (cat# CS-0164261) |
| 18 | 314771-76-1 | MCE |
| 19 | 402855-03-2 | MCE |
| 20 | 1402086-20-7 | MCE (cat# HY-133780/CS-0131960) |

*Approved and investigational oncology agent collection
**MedChemExpress

#### General Chemistry Methods

Unless otherwise noted, all chemical reagents were obtained from commercial suppliers and used without further purification. Anhydrous $CH_3CN$, DMF, and THF were obtained from GlassContour Solvent Systems and were dried over alumina under an argon atmosphere. Solvents were removed using a Buchi rotary evaporator under reduced pressure. Flash column chromatography was performed using a Teledyne ISCO CombiFlash Rf automated chromatography system. $^1H$ and $^{13}C$ NMR spectra were recorded on Varian and Bruker spectrometers (at 500 MHz or at 125 MHz, respectively) and are reported relative to deuterated solvent signals. Data for $^1H$ NMR spectra are reported as follows: chemical shift ($\delta$ ppm), multiplicity (s = singlet, d = doublet, t = triplet, q = quartet, m = multiplet, br = broad, app = apparent), coupling constants (Hz), and integration. Data for $^{13}C$ NMR spectra are reported in terms of chemical shift. High resolution mass spectrometry data were acquired on an Agilent 6520 Accurate-Mass Q-TOF LC/MS System, (Agilent Technologies, Inc.) equipped with a dual electro-spray source, operated in the positive-ion mode. Separation was performed on Zorbax 300SB-C18 Poroshell column (2.1 mm x 150 mm; particle size 5 µm). The analytes were eluted using a water/acetonitrile gradient with 0.1% formic acid. Data were acquired at high resolution (1,700 *m/z*), 4 GHz. To maintain mass accuracy during the run time, an internal mass calibration sample was infused continuously during the LC/MS runs. Data acquisition and analysis were performed using MassHunter Workstation Data Software, LCMS Data Acquisition (version B.06.01) and Qualitative Analysis (version B.07.00). *From Synthetic Ligands for PreQ1 Riboswitches Provide Structural and Mechanistic Insights into Targeting RNA Tertiary Structure*

#### Chemistry experimental procedures

##### Compound 21

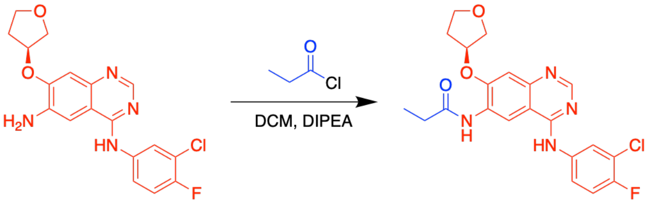


**(*S*)-*N*-(4-((3-chloro-4-fluorophenyl)amino)-7-((tetrahydrofuran-3-yl)oxy)quinazolin-6-yl)propionamide:** (*S*)-*N*4-(3-chloro-4-fluorophenyl)-7-((tetrahydrofuran-3-yl)oxy)quinazoline-4,6-diamine (1.00 g, 2.67 mmol) and propionyl chloride (0.464 mL, 5.34 mmol) combined in 10 mL DCM, 0.5 mL N, N-diisopropylethylamine added. The reaction mixture was left to stir overnight under nitrogen atmosphere at ambient temperature. The following morning, reaction was quenched with 5 mL water and then extracted 3 times with 5 mL DCM. DCM layers were combined and dried with magnesium sulfate, filtered, and concentrated. The resulting residue was separated via normal phase chromatography using a 0-5% MeOH gradient in DCM. 0.17 g pale brown solid obtained (15% yield). $^1H$ NMR (500 MHz, MeOD) δ 9.08 (s, 1H), 8.72 (s, 1H), 7.96 (dd, $J$ = 6.6, 2.6 Hz, 1H), 7.67 (ddd, $J$ = 8.9, 4.2, 2.6 Hz, 1H), 7.38 (d, $J$ = 8.9 Hz, 1H), 7.27 (s, 1H), 5.43 – 5.30 (m, 1H), 4.21 (d, $J$ = 10.6 Hz, 1H), 4.14 – 4.04 (m, 2H), 3.95 (td, $J$ = 8.5, 4.9 Hz, 1H), 2.60 (q, $J$ = 7.5 Hz, 2H), 2.49 (dtd, $J$ = 14.0, 8.2, 6.3 Hz, 1H), 2.38 – 2.25 (m, 1H), 1.29 (t, $J$ = 7.5 Hz, 3H).

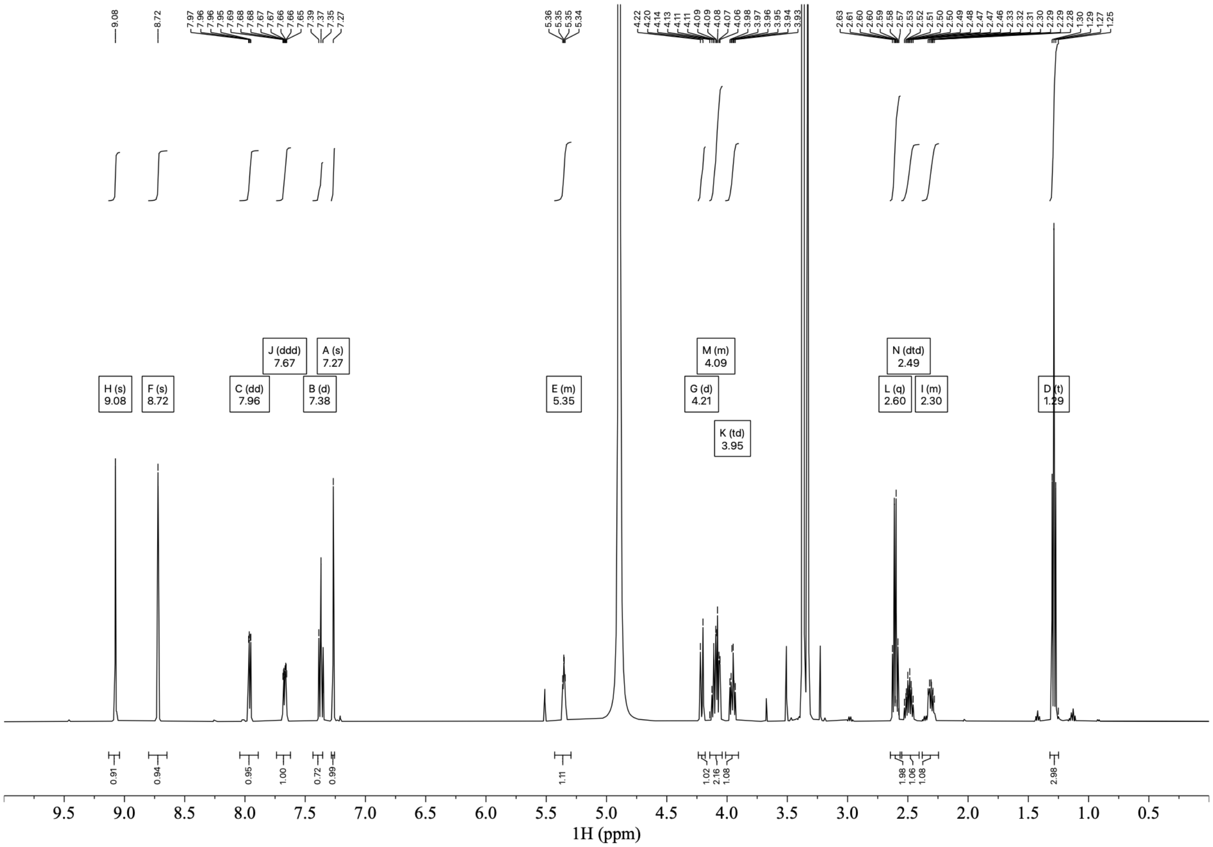

### Compound 22

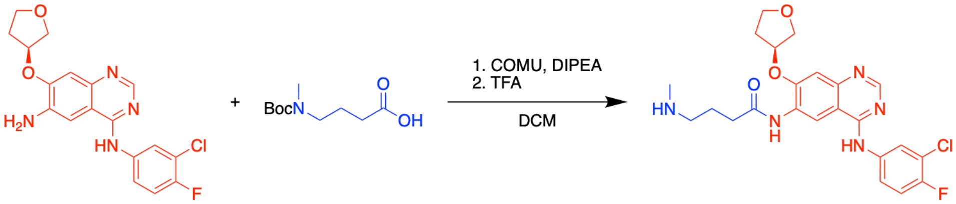


**(S)-N-(4-((3-chloro-4-fluorophenyl)amino)-7-((tetrahydrofuran-3-yl)oxy)quinazolin-6-yl)-4-(methylamino)butanamide:** 4-((tert-butoxycarbonyl)(methyl)amino)butanoic acid (1.739 g, 8.00 mmol) suspended in 10 mL DCM, dissolved after adding 1 mL DMF. N,N-diisopropylethylamine (1.39 mL, 8.00 mmol) added, followed by 4-(6-cyano-2-methyl-7-oxo-4,8-dioxa-2,5-diazadec-5-en-3-ylidene)morpholin-4-ium hexafluorophosphate(V) (3.428 g, 8.000 mmol) and finally (R)-N4-(3-chloro-4-fluorophenyl)-7-((tetrahydrofuran-3-yl)oxy)quinazoline-4,6-diamine (3.000 g, 8.000 mmol). Reaction vessel was capped and left to stir at ambient temperature for 16 hours while progress was followed via LCMS. The following morning, the reaction was washed five times with 10 mL water then DCM layer was dried with magnesium sulfate, filtered, and concentrated, then redissolved in 10 mL DCM / 10 mL TFA and left to stir overnight at ambient temperature. The following morning, reaction was concentrated and then separated via normal phase column chromatography using a 0-20% MeOH (+0.1% triethylamine) gradient in DCM. 2.239 grams of an off-white solid was obtained (59% yield). $^1H$ NMR (500 MHz, $CD_3CN$) δ 8.92 (s, 1H), 8.44 (s, 1H), 7.92 (dd, *J* = 6.8, 2.7 Hz, 1H), 7.55 (ddd, *J* = 9.0, 4.3, 2.7 Hz, 1H), 7.19 (t, *J* = 9.1 Hz, 1H), 7.11 (s, 1H), 5.18 (ddt, *J* = 6.6, 4.2, 1.9 Hz, 1H), 4.07 – 3.94 (m, 2H), 3.84 (td, *J* = 8.4, 4.9 Hz, 1H), 2.61 (t, *J* = 6.8 Hz, 1H), 2.52 (t, *J* = 7.3 Hz, 1H), 2.34 (s, 3H), 2.18 (d, *J* = 9.9 Hz, 8H), 1.94 (p, *J* = 2.5 Hz, 2H), 1.83 (p, *J* = 7.1 Hz, 1H). $^{13}C$ NMR (126 MHz, $CD_3CN$) δ 173.20, 159.08 – 151.69 (m), 149.33, 137.34, 129.47, 125.29, 123.63 (d, *J* = 6.9 Hz), 120.47 (d, *J* = 18.4 Hz), 118.32, 117.10 (d, *J* = 21.9 Hz), 112.69, 110.19, 109.11, 80.32, 73.37, 67.83, 51.63, 36.38, 35.91, 33.49, 30.89, 26.00, 1.82, 1.65. HRMS (QTOF-LCMS) m/z $[M+H]^+$ calc’d for $C_{23}H_{26}ClFN_5O3^+$ 474.1703, found 474.1703.

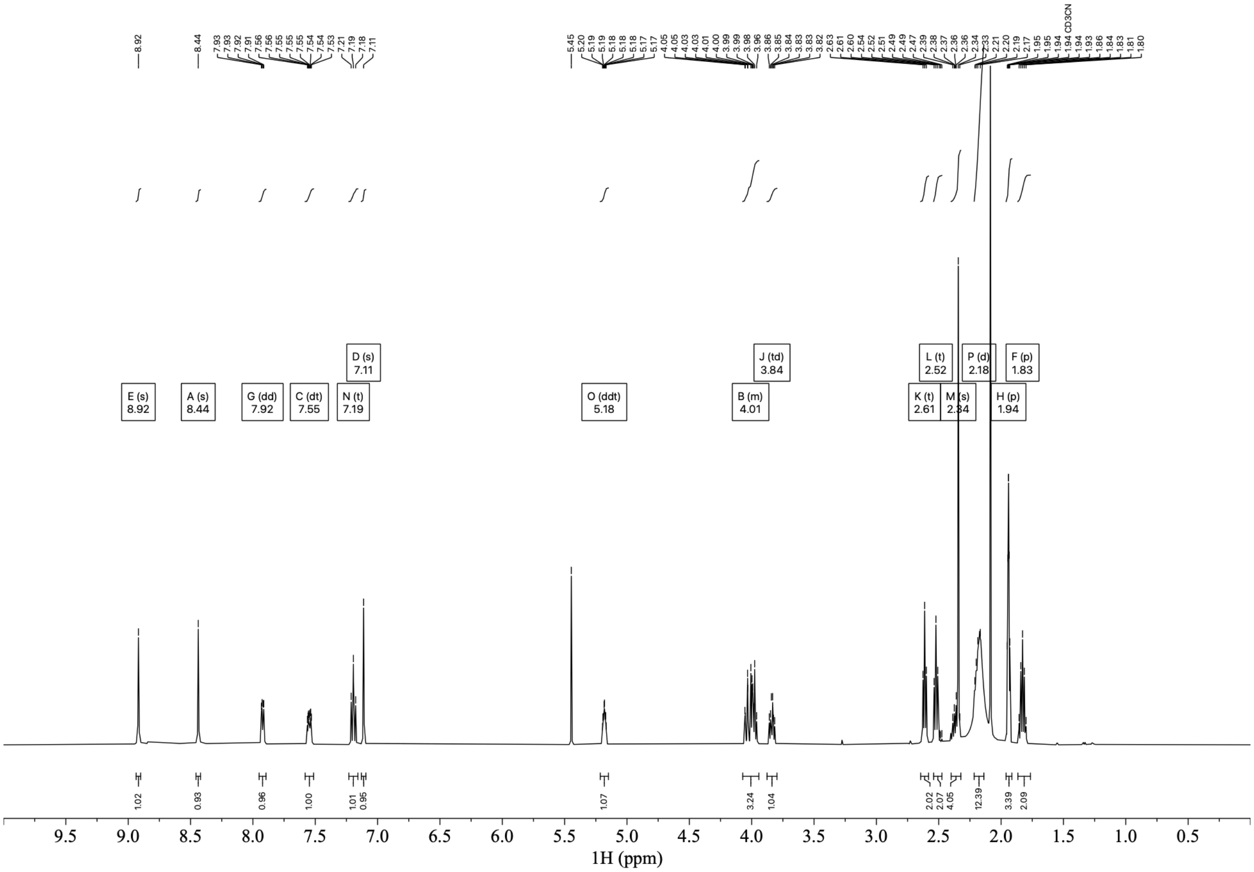

8.92
8.44
7.93
7.93
7.92
7.91
7.56
7.56
7.55
7.55
7.55
7.54
7.54
7.53
7.21
7.19
7.18
7.11
5.45
5.20
5.19
5.19
5.18
5.18
5.18
5.17
5.17
4.05
4.05
4.03
4.03
4.01
4.00
3.99
3.99
3.98
3.96
3.86
3.85
3.84
3.83
3.83
3.82
2.63
2.61
2.60
2.54
2.52
2.51
2.49
2.49
2.47
2.39
2.38
2.37
2.36
2.36
2.34
2.33
2.21
2.20
2.19
2.17
1.95
1.95
1.94
1.94 CD3CN
1.94
1.93
1.86
1.84
1.83
1.81
1.80
D (s) 7.11
J (td) 3.84
L (t) 2.52
P (d) 2.18
F (p) 1.83
E (s) 8.92
A (s) 8.44
G (dd) 7.92
C (dt) 7.55
N (t) 7.19
O (ddt) 5.18
B (m) 4.01
K (t) 2.61
M (s) 2.34
H (p) 1.94
1.02
0.93
0.96
1.00
1.01
0.95
1.07
3.24
1.04
2.02
2.07
4.05
12.39
3.39
2.09
9.5 9.0 8.5 8.0 7.5 7.0 6.5 6.0 5.5 5.0 4.5 4.0 3.5 3.0 2.5 2.0 1.5 1.0 0.5
1H (ppm)

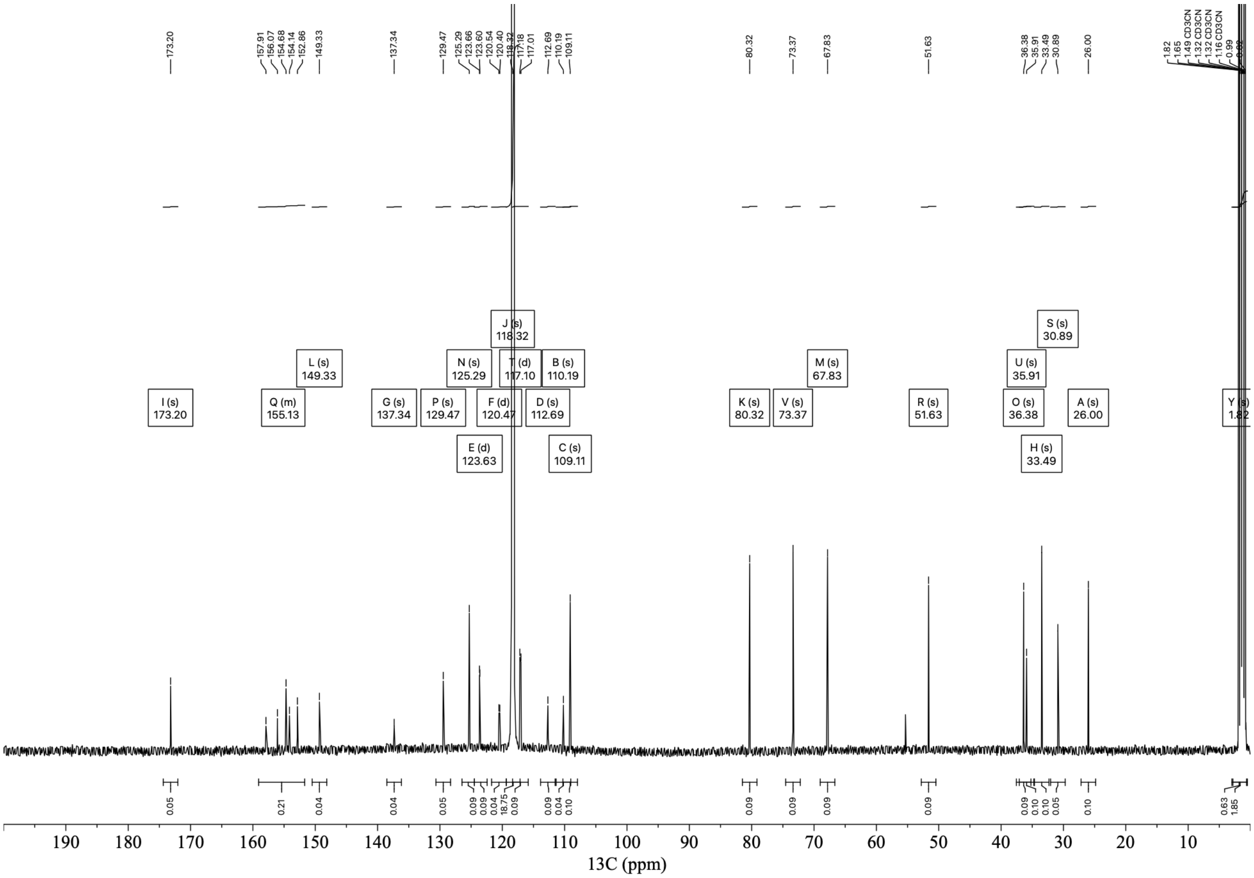

173.20
157.91
156.07
154.68
154.14
152.86
149.33
137.34
129.47
125.29
123.66
123.60
120.54
120.40
118.32
117.18
117.01
112.69
110.19
109.11
80.32
73.37
67.83
51.63
36.38
35.91
33.49
30.89
26.00
1.82
1.65
1.49 CD3CN
1.32 CD3CN
1.32 CD3CN
1.16 CD3CN
0.99
0.82
J (s) 118.32
S (s) 30.89
L (s) 149.33
N (s) 125.29
T (d) 117.10
B (s) 110.19
M (s) 67.83
U (s) 35.91
I (s) 173.20
Q (m) 155.13
G (s) 137.34
P (s) 129.47
F (d) 120.47
D (s) 112.69
K (s) 80.32
V (s) 73.37
R (s) 51.63
O (s) 36.38
A (s) 26.00
Y (s) 1.82
E (d) 123.63
C (s) 109.11
H (s) 33.49
0.05
0.21
0.04
0.04
0.05
0.09
0.09
0.04
18.75
0.09
0.09
0.04
0.10
0.09
0.09
0.09
0.09
0.09
0.10
0.10
0.05
0.10
0.63
1.85
190 180 170 160 150 140 130 120 110 100 90 80 70 60 50 40 30 20 10
13C (ppm)

### Compound 23

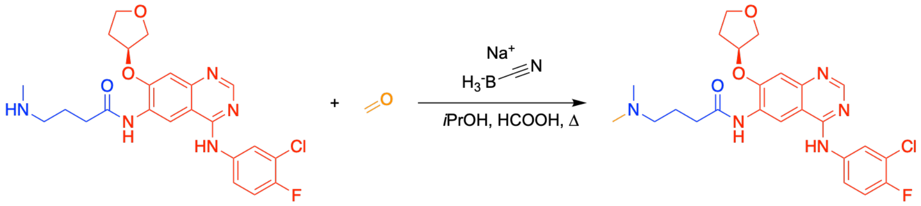


**23** is reported in *Nat Chem Biol* 10, 760–767 (2014) and was synthesized following the synthesis route below.

**(S)-N-(4-((3-chloro-4-fluorophenyl)amino)-7-((tetrahydrofuran-3-yl)oxy)quinazolin-6-yl)-4-(methylamino)butanamide** (78.4 mg, 165 μmol), paraformaldehyde (58.0 mg, 1.931 mmol), and sodium cyanoborohydride (16.0 mg, 254.6 μmol) were suspended in 5 mL isopropanol, followed by the addition of 0.5 mL formic acid. Rection mixture was stirred while refluxing for 30 minutes, and then reaction was cooled and concentrated. The resultant residue dissolved in 10 mL DCM, treated with 5 mL 1 M NaOH (pH ~12). The aqueous layer washed twice with 10 mL DCM, then combined DCM layers were dried with magnesium sulfate, filtered, and concentrated. The mixture was separated via normal phase column chromatography using a 0-20% MeOH (+1% triethylamine) gradient in DCM. 27.9 mg white solid was obtained (35% yield). $^1H$ NMR (500 MHz, $CD_3CN$) δ 8.97 (s, 1H), 8.51 (s, 1H), 8.47 (s, 1H), 8.37 (s, 1H), 7.60 (ddd, *J* = 9.0, 4.2, 2.6 Hz, 1H), 7.23 (t, *J* = 9.0 Hz, 1H), 7.17 (s, 1H), 5.23 (ddt, *J* = 6.5, 4.1, 1.9 Hz, 1H), 4.10 – 3.91 (m, 3H), 3.90 – 3.78 (m, 1H), 3.27 (s, 1H), 2.53 (t, *J* = 7.3 Hz, 2H), 2.39 (h, *J* = 7.6 Hz, 3H), 2.23 (s, 5H), 1.94 – 1.80 (m, 5H), 1.19 – 1.10 (m, 1H). $^{13}C$ NMR (126 MHz, $CD_3CN$) δ 172.92, 159.22 – 151.66 (m), 149.37, 129.57, 125.48, 123.82 (d, *J* = 7.0 Hz), 118.32, 117.16 (d, *J* = 22.2 Hz), 110.24, 109.24, 80.44, 73.35, 67.81 (d, *J* = 7.7 Hz), 59.15, 45.39, 45.30, 35.66, 33.56, 23.95.

### Compound 24

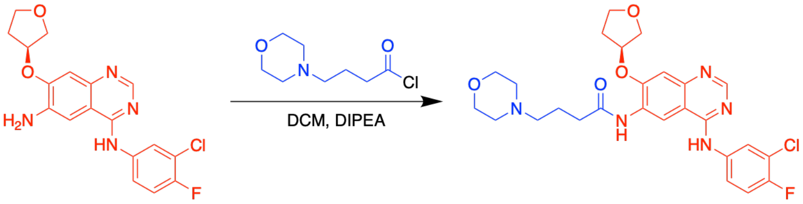


**(*S*)-*N*-(4-((3-chloro-4-fluorophenyl)amino)-7-((tetrahydrofuran-3-yl)oxy)quinazolin-6-yl)-4-morpholinobutanamide:**(*S*)-*N*4-(3-chloro-4-fluorophenyl)-7-((tetrahydrofuran-3-yl)oxy)quinazoline-4,6-diamine (100 mg, 270 μmol) and 4-morpholinobutanoyl chloride (60 mg, 270 μmol) were suspended in 5 mL DCM, the suspension dissolved upon addition of 0.2 mL N,N-diisopropylethylamine. The reaction was capped and left to stir overnight and then concentrated the following morning. The resulting crude residue was separated via normal phase chromatography using a 0-10% methanol gradient (+1% triethylamine) in DCM. 96 mg of a pale brown solid was obtained (67% yield). $^{1}H$ NMR (500 MHz, MeOD) δ 8.81 (s, 1H), 8.49 (s, 1H), 8.01 (dd, *J* = 6.7, 2.6 Hz, 1H), 7.67 (ddd, *J* = 9.0, 4.2, 2.7 Hz, 1H), 7.26 (t, *J* = 9.0 Hz, 1H), 7.20 (s, 1H), 5.32 – 5.26 (m, 1H), 4.60 (s, 3H), 4.15 (d, *J* = 10.5 Hz, 1H), 4.11 – 4.00 (m, 2H), 3.92 (td, *J* = 8.5, 5.0 Hz, 1H), 3.68 (t, *J* = 4.7 Hz, 4H), 2.59 (t, *J* = 7.2 Hz, 2H), 2.47 (ddd, *J* = 20.2, 12.4, 4.7 Hz, 6H), 2.30 – 2.21 (m, 1H), 1.97 (p, *J* = 7.3 Hz, 2H). $^{13}C$ NMR (126 MHz, MeOD) δ 157.68, 153.84, 127.99, 124.46, 122.55 (d, *J* = 7.0 Hz), 116.01 (d, *J* = 22.1 Hz), 114.28, 109.09, 106.89, 79.17, 72.35, 66.82, 66.31, 57.89, 53.33, 48.22, 48.05, 47.88, 34.20, 32.11, 21.89. HRMS (QTOF-LCMS) m/z $[M+H]^+$ calc’d for $C_{26}H_{30}ClFN_6O_4^+$ 530.1965, found 530.1974.

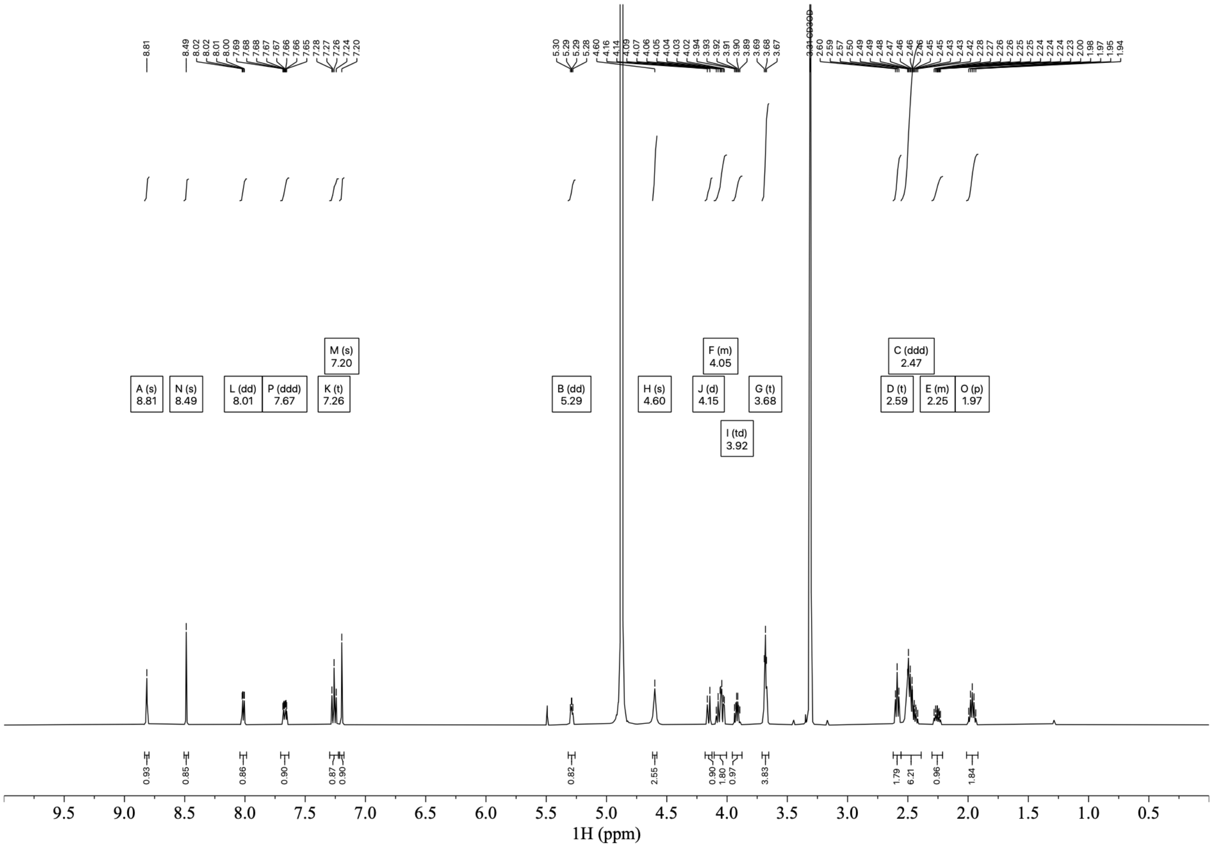

8.81
8.49 8.02 8.02 8.01 8.00 7.69 7.68 7.68 7.67 7.67 7.66 7.66 7.65 7.28 7.27 7.26 7.24 7.20
5.30 5.29 5.29 5.28 4.60 4.16 4.14 4.09 4.07 4.06 4.05 4.04 4.03 4.02 3.94 3.93 3.92 3.91 3.90 3.89 3.69 3.68 3.67
3.31 CD3OD
2.60 2.59 2.57 2.50 2.49 2.49 2.48 2.47 2.46 2.46 2.46 2.45 2.45 2.43 2.43 2.42 2.28 2.27 2.26 2.26 2.25 2.25 2.24 2.24 2.24 2.23 2.00 1.98 1.97 1.95 1.94
A (s) 8.81
N (s) 8.49
L (dd) 8.01
P (ddd) 7.67
M (s) 7.20
K (t) 7.26
B (dd) 5.29
H (s) 4.60
F (m) 4.05
J (d) 4.15
I (td) 3.92
G (t) 3.68
C (ddd) 2.47
D (t) 2.59
E (m) 2.25
O (p) 1.97
0.93 0.85 0.86 0.90 0.87 0.90 0.82 2.55 0.90 1.80 0.97 3.83 1.79 6.21 0.96 1.84
9.5 9.0 8.5 8.0 7.5 7.0 6.5 6.0 5.5 5.0 4.5 4.0 3.5 3.0 2.5 2.0 1.5 1.0 0.5
1H (ppm)

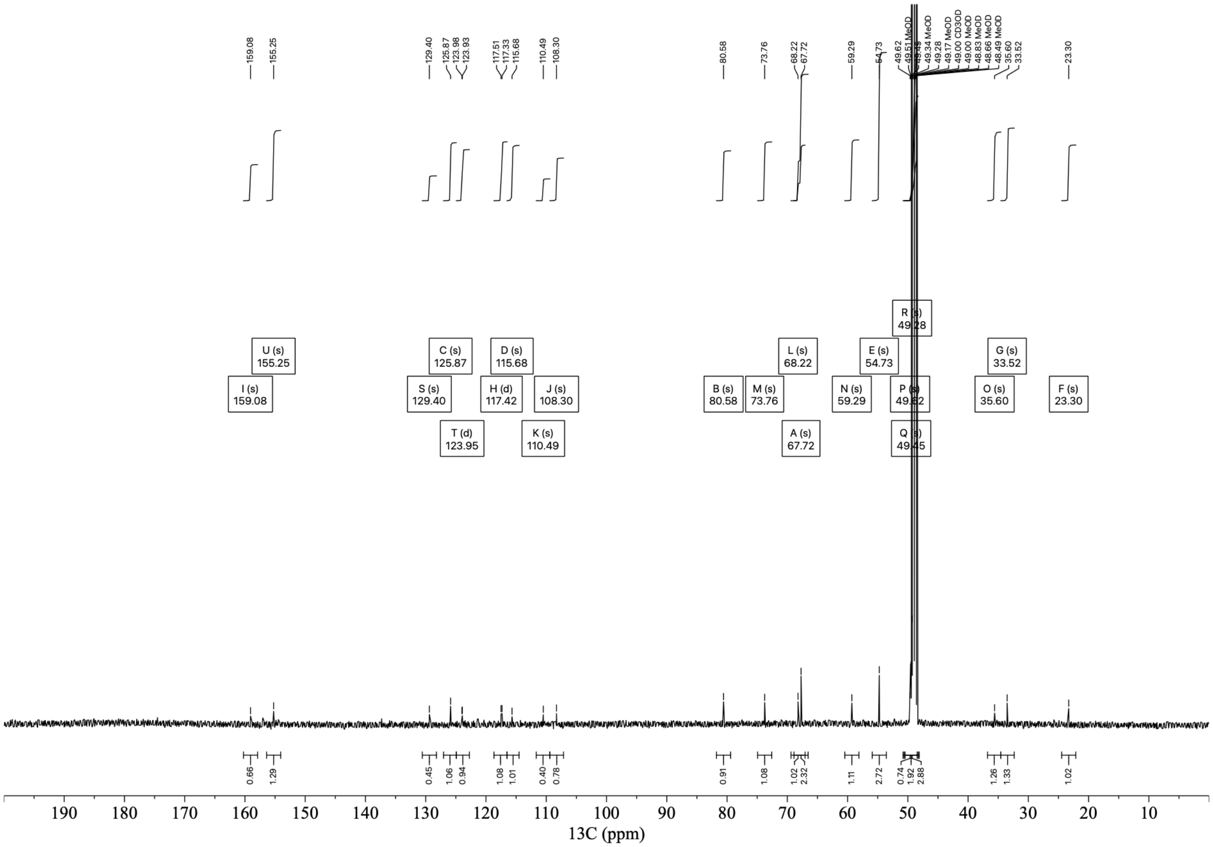

159.08
155.25
129.40
125.87
123.98
123.93
117.51
117.33
115.68
110.49
108.30
80.58
73.76
68.22
67.72
59.29
54.73
49.62
49.51 MeOD
49.45
49.34 MeOD
49.28
49.17 MeOD
49.00 CD3OD
49.00 MeOD
48.83 MeOD
48.66 MeOD
48.49 MeOD
35.60
33.52
23.30
R (s) 49.28
U (s) 155.25
C (s) 125.87
D (s) 115.68
L (s) 68.22
E (s) 54.73
G (s) 33.52
I (s) 159.08
S (s) 129.40
H (d) 117.42
J (s) 108.30
B (s) 80.58
M (s) 73.76
N (s) 59.29
P (s) 49.62
O (s) 35.60
F (s) 23.30
T (d) 123.95
K (s) 110.49
A (s) 67.72
Q (s) 49.45
0.66
1.29
0.45
1.06
0.94
1.08
1.01
0.40
0.78
0.91
1.08
1.02
2.32
1.11
2.72
0.74
1.92
2.88
1.26
1.33
1.02
190 180 170 160 150 140 130 120 110 100 90 80 70 60 50 40 30 20 10
13C (ppm)
